# Hexokinase II activity defines the glycolytic threshold for distinct mitophagy pathways

**DOI:** 10.64898/2026.12.17.774765

**Authors:** Philippa Rosewell, Zhiyuan Li, George F.G. Allen, Ian G. Ganley

## Abstract

Mitophagy, the selective degradation of mitochondria, is not only a damage response: it also degrades functional, respiring mitochondria to drive metabolic reprogramming. Removing mitochondria that still generate ATP is energetically costly, so such a pathway should demand more glycolytic capacity than one which clears depolarised mitochondria. We find that distinct mitophagy pathways are separated by a glycolytic threshold. Loss of hexokinase II (HK2), a HIF1 target catalysing the first committed step of glycolysis, suppresses HIF1-dependent mitophagy, whereas loss of the constitutive isoform HK1 does not. In contrast, depolarisation-induced mitophagy is unaffected by either and is blocked only once flux is lost, by deleting glucose 6-phosphate isomerase or HK1 and HK2 together; accordingly, it needs ∼20-fold more 2-deoxyglucose to block than HIF1-dependent mitophagy. HK2 catalytic activity, not its mitochondrial residence, is required, and the block lies early, at ULK1 complex activation, sparing starvation-induced autophagy. Moreover, HK2 and NIX together are sufficient to drive mitophagy in HIF1α-null cells, placing HK2 alongside, rather than upstream of, receptor induction. We propose that different mitophagy pathways have distinct energetic requirements.

## INTRODUCTION

Mitophagy (selective autophagy of mitochondria) has been primarily studied as a response to mitochondrial damage. Mitochondrial depolarisation triggers one of the best characterised mitophagy pathways, the PINK1/Parkin pathway (Agarwal & Muqit, 2022; Goodall *et al*, 2022; Martens & Ganley, 2026). Stabilisation of PINK1 (PTEN-induced kinase 1) at the outer mitochondrial membrane (OMM) [3,4] leads to phosphorylation of S65 of both Parkin’s ubiquitin-like domain and of ubiquitin itself (Kane *et al*, 2014; Kazlauskaite *et al*, 2015; Kondapalli *et al*, 2012; Koyano *et al*, 2014). Phospho-S65 ubiquitin recruits and allosterically activates the E3 ligase Parkin, while phosphorylation of Parkin primes it for this activation; both events are required for full Parkin activity. Activated Parkin then ubiquitylates OMM proteins, generating further substrate for PINK1 and establishing a feed-forward loop that builds poly-phospho-ubiquitin chains on the mitochondrial surface. These chains are recognised by sequestosome-like receptors (SLRs) such as NDP52 and Optineurin, which are essential for PINK1/Parkin mitophagy (Lazarou *et al*, 2015). Although the PINK1/Parkin pathway is of importance for damage-induced mitophagy, it has become evident that other mitophagy pathways contribute to turnover of healthy mitochondria, something that can become harmful if not regulated appropriately, resulting in diseases such as Mitochondrial DNA Depletion Syndrome 13 (Cao *et al*, 2023; Chen *et al*, 2023; Elcocks *et al*, 2023; Nguyen-Dien *et al*, 2023). These pathways are triggered by different stimuli and act on mitochondria in very different states, which raises the question of whether they also place different demands on the cell that executes them.

Hypoxia inducible factor 1 (HIF1)-dependent mitophagy has been implicated in development and differentiation of a variety of cell types in diverse contexts (Esteban-Martínez *et al*, 2017; Ordureau *et al*, 2021; Sandoval *et al*, 2008; Schweers *et al*, 2007; Zhao *et al*, 2020). Hypoxia results in activation of the HIF1 transcription factor, a heterodimer of HIF1α and HIF1β. HIF1β is constitutively present in the nucleus, whereas HIF1α is unstable: under normoxia, the prolyl hydroxylases (PHDs) use molecular oxygen as a co-substrate to hydroxylate HIF1α, and subsequent ubiquitylation by VHL targets it for proteasomal degradation (Maxwell *et al*, 1999). HIF1α is therefore the limiting subunit and in its absence no HIF1-dependent transcription occurs. Hypoxia reduces PHD activity and HIF1α is no longer degraded; the resulting HIF1α/β heterodimer can elicit its multifaceted transcriptional activity (Masoud & Li, 2015). HIF1 transcriptionally regulates a number of genes involved in cellular processes including glycolysis, proliferation, and apoptosis (Dengler *et al*, 2014). Hypoxia-induced mitophagy, which does not require PINK1 or Parkin, is dependent on HIF1 and its transcriptional regulation of mitophagy receptors NIX and BNIP3 (Martens & Ganley, 2026). This has been demonstrated both *in vitro* and *in vivo* (Esteban-Martínez *et al*., 2017; Sandoval *et al*., 2008; Schweers *et al*., 2007; Wilhelm *et al*, 2022; Zhao *et al*., 2020). *In vitro*, true hypoxia can be technically challenging to replicate. However, the PHDs also require iron as a catalytic co-factor, and iron chelation can therefore be used to mimic hypoxia (Schofield & Ratcliffe, 2004). We have previously shown that treatment with the iron chelator deferiprone (DFP) stabilises HIF1α and induces a strong HIF1-dependent mitophagy response (Allen *et al*, 2013; Wilhelm *et al*., 2022; Zhao *et al*., 2020).

Mitochondria are key metabolic organelles and their turnover regulates, and therefore must be regulated by, the metabolic status of the cell. Changes in metabolic dependence between glycolysis and oxidative phosphorylation are important for normal development (Esteban-Martínez *et al*., 2017) but can also contribute to disease. This is relevant in the case of Mitochondrial DNA Depletion Syndrome 13, where excessive or mistimed mitochondrial turnover depletes the organelle population (Cao *et al*., 2023; Chen *et al*., 2023; Elcocks *et al*., 2023; Nguyen-Dien *et al*., 2023), but also in cancer, where the hypoxic tumour environment requires a shift towards a glycolytic state in the Warburg effect, a process in which HIF1 plays a key role (Burns & Manda, 2017; Semenza, 2013; Warburg, 1925). Correct maintenance of the balance between these metabolic pathways is therefore key for cellular health (Esteban-Martínez *et al*., 2017). It seems logical that this relationship is necessarily reciprocal: degrading mitochondria removes oxidative phosphorylation capacity, so a cell can only afford substantial mitophagy if it can meet its energy demands glycolytically. However, this has not yet been experimentally proven.

Here, we compare the glycolytic requirements of HIF1-dependent and depolarisation-induced mitophagy and find that the two pathways are separated by a glycolytic threshold. We show that hexokinase II (HK2), the HIF1-regulated enzyme that catalyses the first committed step of glycolysis, is required for HIF1-dependent mitophagy, and that this requirement is for its catalytic activity rather than for its residence at the OMM. Induction of the HIF1-dependent pathway itself increases glycolytic flux, and loss of glycolytic flux attenuates mitophagy but not bulk autophagy, indicating a specific requirement rather than a general block to autophagic capacity. The block lies early in the pathway, at activation of the ULK1 complex, and occurs under genuine hypoxia. Importantly, we find that co-expression of HK2 and NIX robustly enhances mitophagy in the absence of any hypoxic stimulus. By contrast, the damage-induced pathway tolerates loss of HK2 and is attenuated only by near-complete loss of flux, needing a ∼20-fold higher concentration of 2-deoxyglucose to block it. Taken together, these data define minimum energy requirements for different mitophagy pathways and highlight a key role for glycolysis in the early stages of mitophagy initiation.

## RESULTS

### HIF1-dependent mitophagy is dependent on functional glycolytic flux

We have previously shown that induction of mitophagy with the iron chelator DFP is dependent on the hypoxia-inducible transcription factor HIF1α (Zhao *et al*., 2020). It is widely accepted that the key transcriptional targets of HIF1 required to drive mitophagy are BNIP3 and NIX (Martens & Ganley, 2026). Therefore, to determine if increased expression of NIX alone is sufficient to drive mitophagy in cells, we overexpressed FLAG-tagged NIX in *mito*-QC ARPE-19 cells (Montava-Garriga *et al*, 2020). *Mito*-QC is a well characterised mitophagy reporter in which a tandem mCherry-GFP tag is targeted to the OMM (Allen *et al*., 2013). Delivery of mitochondria to the acidic lysosomal lumen quenches the GFP signal while mCherry remains stable, so mitophagy is measured as the appearance of discrete mCherry-only puncta, termed mitolysosomes. These can be quantified by microscopy or flow cytometry (Montava-Garriga *et al*., 2020; Wilhelm *et al*., 2022). Cells overexpressed NIX to a level comparable to that observed in DFP-treated wild type (WT) cells, which were transduced with an empty vector (EV) as a control (Fig. 1A). This level of expression was sufficient to modestly enhance mitophagy compared to untreated EV cells (Fig. 1B). However, this level of mitophagy was approximately four-fold less than in EV cells treated with DFP, even though the level of NIX was comparable. This suggests that factors other than NIX, which is critical for DFP-induced mitophagy (Wilhelm *et al*., 2022), play an important role in HIF1-mediated mitophagy.

**Figure 1.**
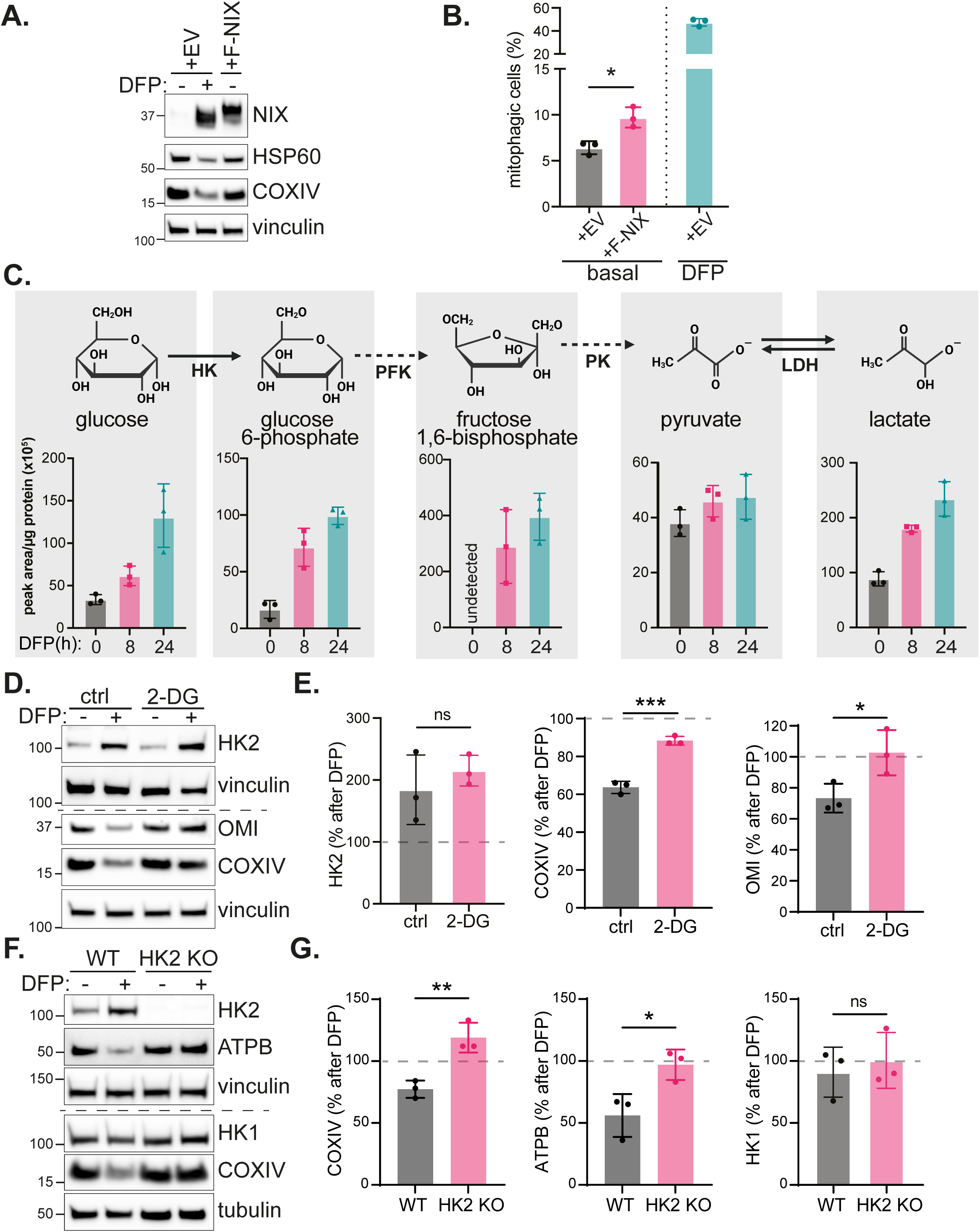
DFP-induced mitophagy requires Hexokinase II. **A**. Representative western blot of ARPE-19 mito-QC WT cells stably expressing constructs as indicated. Cells were treated for 24 hours ± 1 mM DFP. **B**. Quantification of mitophagic cells from A analyzed by flow cytometry. n=3, Student’s t-test (+EV basal vs F-NIX basal only). **C**. Quantification of metabolites in SH-SY5Y cells in response to 0, 8 or 24 hours 1 mM DFP treatment. Metabolites are shown below the corresponding stage in glycolysis with relevant enzymes annotated. HK = hexokinase, PFK = phosphofructokinase, PK = pyruvate kinase, LDH = lactate dehydrogenase. **D**. Representative western blot of ARPE-19 cells treated for 24 hours ± 1 mM DFP in complete media or media containing 10 mM 2-DG. **E**. Quantification of D. **F**. Representative western blot of ARPE-19 WT or HK2 KO cells treated for 24 hours ± 1 mM DFP. **G**. Quantification of F. **E, and G:** dotted line indicates 100%. n=3, Student’s t-test.

It is well established that HIF1 controls transcription of several genes involved in metabolism (Benita *et al*, 2009; Ratcliffe *et al*, 1998) and we explored this next. Cells were incubated ± DFP for 8 or 24 hours and levels of glycolytic metabolites were measured by mass spectrometry (Fig. 1C). A DFP-dependent increase of multiple glycolytic metabolites was seen. Of note, levels of glucose 6-phosphate, the first product of glycolysis, were increased, as were levels of lactate, the final product of anaerobic respiration. Levels of glucose were also increased, which might reflect an increase in expression of glucose transporters, known transcriptional targets of HIF1 (Calvert *et al*, 2006; Hayashi *et al*, 2004). This suggests that DFP treatment drives cells towards a more glycolytic state.

We set out to understand if glycolytic flux might in turn be important for mitophagy. To address this, we first used the glucose analogue, 2-deoxyglucose (2-DG). 2-DG is phosphorylated by hexokinase (predominantly HK2 in highly glycolytic cells) to form 2-deoxyglucose 6-phosphate, which cannot then be isomerised into fructose 6-phosphate. This blocks downstream glycolytic flux and results in accumulation of 2-deoxyglucose 6-phosphate which allosterically and competitively inhibits HK2 activity (Pajak *et al*, 2019). ARPE-19 WT cells were treated with 10 mM 2-DG and 1 mM DFP for 24 hours and mitochondrial protein levels were assessed by western blot (Fig. 1D and E). DFP treatment resulted in increased expression of HK2 as expected, due to HIF1 stabilisation, which was unaffected by co-treatment with 2-DG. DFP treatment induced mitophagy, as indicated by turnover of the mitochondrial proteins OMI and COXIV. However, co-treatment with 2-DG resulted in a block in DFP-induced mitophagy; turnover of OMI and COXIV was significantly reduced compared to DFP-only conditions. This indicates that glycolytic flux is essential for DFP-induced mitophagy.

### Hexokinase II is required for mitophagy

We had previously shown that DFP-induced mitophagy increased the expression of HK2, at both transcript and protein levels (Zhao *et al*., 2020). Given this, combined with the observed increase in glucose 6-phosphate levels and the fact that 2-DG blocked mitophagy, we next investigated whether HK2 plays a direct role in HIF1-dependent mitophagy.

To assess the involvement of HK2 in HIF1-dependent mitophagy, we generated ARPE-19 HK2 knockout (KO) cells using CRIPSR/Cas9 gene editing. HIF1-dependent mitophagy was induced by treating cells with DFP for 24 hours and analysed by western blot (Fig. 1F and G). In WT cells, an increase in HK2 levels was observed following DFP treatment, as before (Fig. 1D and E) and the levels of mitochondrial proteins COXIV and ATPB were reduced, indicating successful induction of mitophagy. However, this reduction in the mitochondrial markers was essentially blocked in the HK2 KO cells. These data are consistent with the 2-DG data, indicating that HK2 is essential for HIF1-dependent degradation of mitochondrial proteins.

ARPE-19 cells also express HK1, a hexokinase that shares ∼74% sequence identity with HK2 (Altschul *et al*, 1990). Examination of HK1 levels by western blot indicated that HK1 protein levels do not change following DFP treatment, nor do they increase in response to loss of HK2 (Fig. 1F and G). This suggests that the increase in glucose 6-phosphate levels and glycolysis observed upon DFP treatment is primarily due to increased HK2 expression. To determine whether HK1 is also required for mitophagy, we generated ARPE-19 HK1 KO cells using CRISPR/Cas9 gene editing. ARPE-19 WT and HK1 KO cells were treated with DFP for 24 hours to induce mitophagy and protein levels assessed by western blot (Fig. S1A and B). In both WT and HK1 KO cells, turnover of mitochondrial proteins HSP60 and OMI in response to DFP treatment occurred to comparable levels, with even a significant increase in turnover of HSP60 in HK1 KO cells, indicating there is no impairment to HIF1-dependent mitophagy. The requirement for HK2 in HIF1-dependent mitophagy was also confirmed using hypoxia to induce mitophagy. Hypoxia (growth of cells in 1% O_2_) resulted in stabilisation of HIF1α, NIX, and BNIP3 indicating successful induction of the HIF1 pathway in both WT and HK2 KO cells (Fig. S1C and D). Formation of mitolysosomes was assessed by microscopy using the *mito*-QC reporter (Fig. S1E and F). Consistent with DFP treatment, HK2 KO cells showed a significant reduction in mitolysosome formation under hypoxia relative to WT cells.

### Hexokinase II catalytic activity is required for mitophagy

Given the necessity for HK2 in HIF1-dependent mitophagy, we wanted to further understand how HK2 is involved in this pathway. HK2 reversibly associates with the OMM via an interaction with voltage-dependent anion channel (VDAC) isoforms (Golshani-Hebroni & Bessman, 1997). The mitochondrial localization of HK2 has been reported to be important for interplay between glycolysis and mitochondrial function, particularly in the context of the Warburg effect which occurs in cancer cells (Lemasters & Holmuhamedov, 2006). In the context of mitophagy, dissociation of HK2 from the mitochondrial membrane has been reported to positively regulate PINK1/Parkin mitophagy (Tan *et al*, 2019). As the HIF1-dependent pathway does not rely on PINK1 and Parkin (Allen *et al*., 2013; Zhao *et al*., 2020) we wondered whether the mitochondrial localization of HK2 is required to permit HIF1-dependent mitophagy.

Localization of HK2 to mitochondria is dependent on the rate of glycolysis; high levels of glucose 6-phosphate cause dissociation of HK2 from the mitochondria as a feedback mechanism (Lemasters & Holmuhamedov, 2006; Rose & Warms, 1967). As we have shown that DFP treatment causes an increase in glucose 6-phosphate levels (Fig. 1C), one might therefore expect that treatment with DFP would cause release of HK2 from the mitochondrial membrane as a result. To test this, ARPE-19 cells were treated with DFP for 24 hours and stained for endogenous HK2 and mitochondrial marker ATPB (Fig. S2A and B). HK2 clearly co-localised with mitochondria under control conditions (approximately 80% of HK2 overlapped with ATPB), but no change to localisation was seen following DFP treatment. The increase in HK2 signal intensity observed is due to the stabilisation of HIF1α and increased expression of HK2 (as noted in Fig. 1). This suggests DFP does not cause glucose 6-phosphate levels to increase to the threshold required for release of HK2 into the cytoplasm.

To further investigate the role of HK2 localization in HIF1-dependent mitophagy, we returned to the APRE-19 HK2 KO cell line. An N-terminal truncation mutant of HK2 (ΔN) has been described, which lacks the mitochondrial binding peptide sequence resulting in cytosolic HK2 localisation (Sui & Wilson, 1997). Exogenous HK2 ΔN (HK2 KO + ΔN), HK2 WT (HK2 KO + WT) or an empty vector control (HK2 KO + EV) were stably expressed in ARPE-19 HK2 KO cells using retroviral transduction. Expression levels were comparable across both HK2 KO + WT and HK2 KO + ΔN cells (Fig. 2A). Localisation was confirmed by immunofluorescence, with HK2 KO + WT cells displaying colocalization of HK2 and ATPB while loss of HK2 mitochondrial localization was observed in HK2 KO + ΔN cells (Fig. S2C and D). As with endogenous protein, the colocalization of exogenous HK2 and ATPB did not change upon treatment with DFP, in either HK2 KO + WT or HK2 KO + ΔN cells.

**Figure 2.**
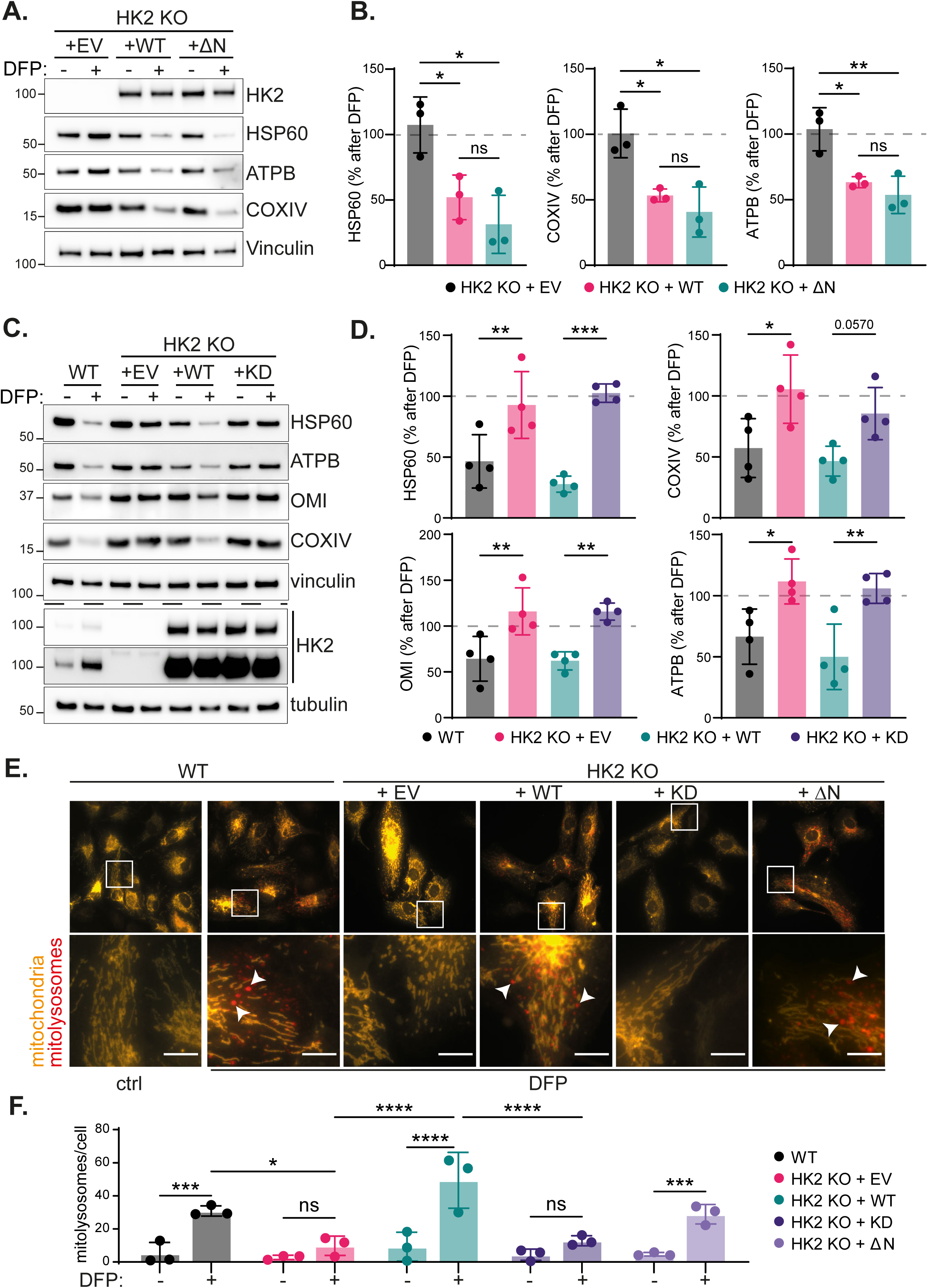
Hexokinase II catalytic activity is essential for DFP-induced mitophagy. **A**. Representative western blot of ARPE-19 HK2 KO cells stably expressing HK2 constructs as indicated. Cells were treated for 24 hours ± 1 mM DFP. **B**. Quantification of A. Dotted line indicates 100%. n=3, one-way ANOVA followed by Sidak’s post-hoc test. **C**. Representative western blot of ARPE-19 WT or HK2 KO cells stably expressing HK2 constructs as indicated, treated for 24 hours ± 1 mM DFP. **D**. Quantification of C. Dotted line indicates 100%. n=4, one-way ANOVA followed by Sidak’s post-hoc test. **E**. Representative images of ARPE-19 *mito*-QC WT or HK2 KO cells, expressing HK2 constructs as indicated. Cells were treated for 24 hours ± 1 mM DFP. Red only puncta (arrowheads) indicate mitolysosomes. Scale bar = 10 µm. **F**. Quantification of E. n=3, two-way ANOVA followed by Tukey’s post-hoc test.

To assess the impact of loss of mitochondrial HK2 localization on mitophagy, cells were treated with DFP for 24 hours and cell lysates were analyzed by western blot (Fig. 2A and B). Consistent with our earlier results, no loss of mitochondrial proteins was observed in HK2 KO + EV cells following DFP treatment. Importantly, DFP mitophagy was restored in HK2 KO + WT cells, as indicated by significant loss of mitochondrial proteins HSP60, COXIV and ATPB. This confirms mitophagy impairment is due to loss of HK2 and not clonal effects that can occur during CRISPR line production. Loss of HK2 mitochondrial localization did not result in impairment of mitophagy; degradation of mitochondrial proteins occurred to a similar extent in HK2 KO + ΔN and HK2 KO + WT cells. This suggests that the localization of HK2 at the outer mitochondrial membrane is not required for HIF1-dependent mitophagy.

### Hexokinase II kinase activity is essential for HIF1-dependent mitophagy

As mitochondrial localization of HK2 is not required for HIF1-dependent mitophagy, the next question, therefore, is whether the kinase activity of HK2 is required. HK2 contains a catalytic binding site in both the C-terminal and N-terminal domains and therefore requires two mutations, D209A and D657A, to render it catalytically dead (kinase dead - KD) (Ardehali *et al*, 1996). Exogenous HK2 KD (HK2 KO + KD), HK2 WT (HK2 KO + WT) or an empty vector control (HK2 KO + EV) were stably expressed in ARPE-19 HK2 KO cells using retroviral transduction. Cells were treated with DFP for 24 hours and cell lysates were assessed by western blot (Fig. 2C and D). Similar levels of overexpression were achieved for both HK2 KO + KD and HK2 KO + WT, though levels were higher than endogenous HK2. In contrast to HK2 ΔN, HK2 KD was unable to rescue DFP-induced mitophagy in HK2 KO cells; levels of mitochondrial proteins HSP60, COXIV, OMI and ATPB were not decreased following DFP treatment. This contrasted with HK2 KO + WT in which the indicated mitochondrial proteins were decreased to a level comparable with endogenous WT cells (Fig. 2D). This indicates that the catalytic activity of HK2 is required for degradation of mitochondrial proteins following mitophagy induction with DFP.

To confirm the above finding using an orthogonal technique, formation of mitolysosomes was again assessed using the *mito*-QC reporter (Fig. 2E and F). Results here reflected the western blot data, with comparable levels of DFP-induced mitolysosomes observed in WT, HK2 KO + WT, and HK2 KO + ΔN cells. In contrast, DFP did not increase mitolysosome numbers in HK2 KO + EV or HK2 KO + KD cells. Taken together, both western blot and *mito*-QC assay indicate that the catalytic activity of HK2, but not its mitochondrial localization, is essential for HIF1-dependent mitophagy.

### HK2 and NIX overexpression drive mitophagy in the absence of HIF1α

As HIF1α also transcriptionally regulates NIX and BNIP3, we wondered if loss of HK2 impacted these, potentially via a feedback mechanism. To examine the role of HK2 in this context, ARPE-19 WT or HK2 KO cells stably expressing an empty vector (HK2 KO + EV), HK2 WT (HK2 KO + WT) or catalytically dead HK2 (HK2 KO + KD) were treated with DFP for 24 hours and levels of HIF1α, NIX, and BNIP3 were assessed by western blot (Fig. 3A and B). Surprisingly, we observed a significant decrease in stabilisation of HIF1α, NIX and BNIP3 in HK2 KO + EV compared to WT. This appeared to be, at least in part, related to the catalytic activity of HK2 as NIX and BNIP3 levels were also significantly lower in HK2 KO + KD cells compared to HK2 + WT cells. This indeed suggests a potential feedback mechanism whereby loss of HK2 activity alters HIF1 pathway activation, something which has been reported for other metabolic intermediates (Hagos *et al*, 2012; Kaelin & Ratcliffe, 2008).

**Figure 3.**
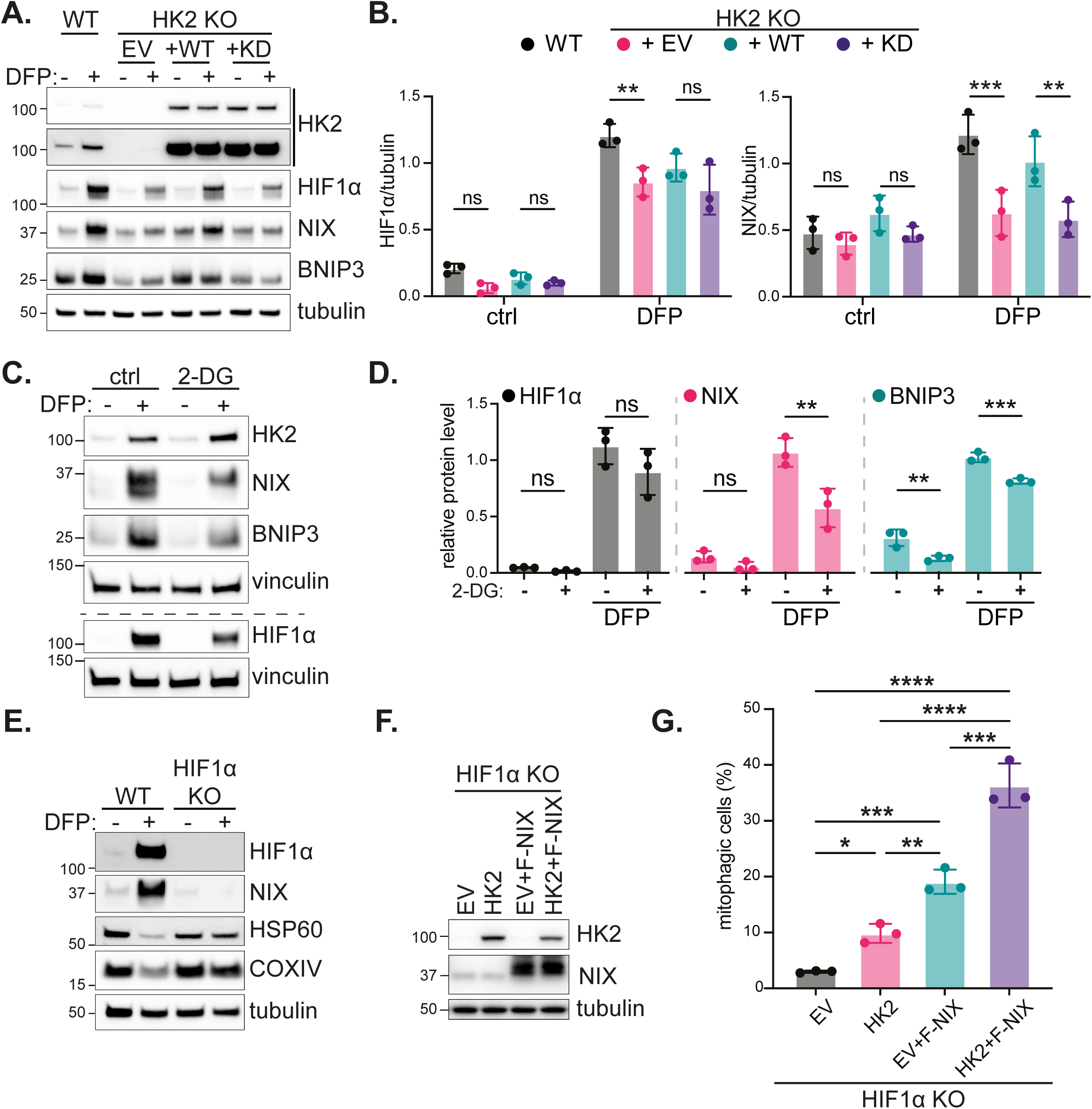
Hexokinase II and NIX synergise to enhance mitophagy. **A**. Representative western blot of ARPE-19 WT or HK2 KO cells stably expressing constructs as indicated. Cells were treated for 24 hours ± 1 mM DFP. **B**. Quantification of A. n=3, two-way ANOVA followed by Sidak’s post-hoc test. **C**. Representative western blot of ARPE-19 WT cells treated for 24 hours ± 1 mM DFP in complete media or with 10 mM 2-DG. **D**. Quantification of C. n=3, two-way ANOVA followed by Fisher’s LSD post-hoc test. N.B. Statistics were performed separately for HIF1α, NIX and BNIP3 but are shown together for ease. **E**. Representative western blot of ARPE-19 HIF1α KO cells treated for 24 hours ± 1 mM DFP. **F**. Representative western blot of ARPE-19 *mito*-QC HIF1α KO cells expressing constructs as indicated. **G**. Quantification of mitophagy cells from F, analyzed by flow cytometry. n=3, one-way ANOVA followed by Tukey’s post-hoc test.

To examine this further, ARPE-19 WT cells were treated with 2-DG and DFP for 24 hours and mitochondrial protein levels were assessed by western blot (Fig. 3C and D). DFP treatment resulted in stabilisation of HIF1α, NIX and BNIP3 in both complete media and media containing 2-DG. However, despite this increase, levels of all three proteins appeared to be lower when cells were cultured with 2-DG. The effect was less than that observed in HK2 KO cells, even though mitophagy was blocked to a comparable degree (compare Fig. 1D and E with F and G). This suggests that HK2 activity could work in a positive feedback loop to maintain HIF1-mediated transcription of BNIP3 and NIX. However, we do note that under hypoxia, the levels of HIF1α and NIX were not reduced by a lack of HK2 although there was a slight, but significant, decrease in BNIP3 levels (Fig. S1C and D). While this could reflect differential effects of DFP versus hypoxia, or clonal variation in producing the KO cells, it suggests that loss of HK2 impacts HIF1-dependent mitophagy via additional mechanisms outside of NIX/BNIP3 levels, such as loss of glycolytic flux and altered energy production (see below).

To better elucidate the contributions of glycolysis and the mitophagy receptor NIX, we aimed to bypass the requirement for HIF1α stabilisation by directly increasing glycolytic flux by overexpression of HK2 and increasing mitophagy receptor capacity by overexpression of NIX. To isolate the roles of HK2 and NIX in mitophagy, we generated ARPE-19 HIF1α KO cells using CRISPR/Cas9 gene editing. As expected, this cell line showed no stabilisation of NIX levels following treatment with DFP (Fig. 3E). Levels of mitochondrial proteins HSP60 and COXIV were also maintained following DFP treatment, demonstrating a block in DFP-induced mitophagy in line with previous literature (Zhao *et al*., 2020).

In these ARPE-19 HIF1α KO cells, we transiently transduced retroviral particles to express empty vectors (EV), untagged HK2 (HK2), FLAG-NIX (F-NIX), or a combination of both untagged HK2 and FLAG-NIX (HK2 + F-NIX) as shown in Fig. 3F. All cells also expressed the *mito*-QC reporter to allow assessment of mitophagy levels by flow cytometry (Fig. 3G). HIF1α KO + F-NIX cells showed a modest increase in basal mitophagy, in line with previous data (Fig. 1A and B). Interestingly, HIF1α KO + HK2 cells also showed an increase in basal mitophagy, which suggests that expression of HK2 alone is sufficient to induce mitophagy in the absence of HIF1α, despite low receptor expression. This supports a key role for glycolysis in mediating mitophagy, even without stimulus. Mitophagy levels were lower than in cells expressing NIX alone and this likely indicates that the mitophagy receptor is a limiting factor. Importantly, combined expression of both NIX and HK2 resulted in a much higher level of mitophagy than expression of either alone. This suggests that both NIX and HK2 are critical for this mitophagy pathway; the overexpression of one is not sufficient to compensate for the loss of the other. Furthermore, this indicates that NIX and HK2 are sufficient to induce a mitophagy response in the absence of HIF1α and define the minimum requirements for HIF1-dependent mitophagy as functional glycolytic flux and sufficient receptor expression.

### Hexokinase II kinase activity regulates DFP-induced autophagosome formation and ULK1 activity

Given that glycolytic flux appears essential for HIF1-dependent mitophagy, we wanted to determine at what point in the autophagy pathway glycolysis is required. A crucial early stage of autophagy is formation of a *de novo* double-membraned structure, which at its conception is termed the phagophore. In HIF1-dependent mitophagy, the mitophagy receptors BNIP3 or NIX recruit the autophagy machinery, via direct interaction with WIPI2 or 3 proteins, to initiate phagophore formation at the mitochondrion (Adriaenssens *et al*, 2025; Bunker *et al*, 2023). In order to examine whether phagophore initiation was affected by loss of HK2, cells were treated with DFP for 24 hours and stained for WIPI2 and the mitochondrial protein COXIV (Fig. 4A and B). In WT cells, treatment with DFP resulted in a significant increase in WIPI2 puncta throughout the mitochondrial network. In contrast, puncta numbers were reduced in HK2 KO + EV cells, where there was no significant increase following DFP treatment. DFP-induced WIPI2 puncta numbers were restored by re-expression of WT, but not KD, HK2. This is consistent with the observed effects on mitophagy (Fig. 2) and indicates a requirement for HK2 kinase activity in the early stages of mitophagy initiation. Given our observation of reduced NIX levels in HK2 KO cells treated with DFP, this could support a model whereby reduced glycolysis affects receptor stabilisation and therefore impairs recruitment of autophagy initiation machinery via the NIX-WIPI2/3 interaction.

**Figure 4.**
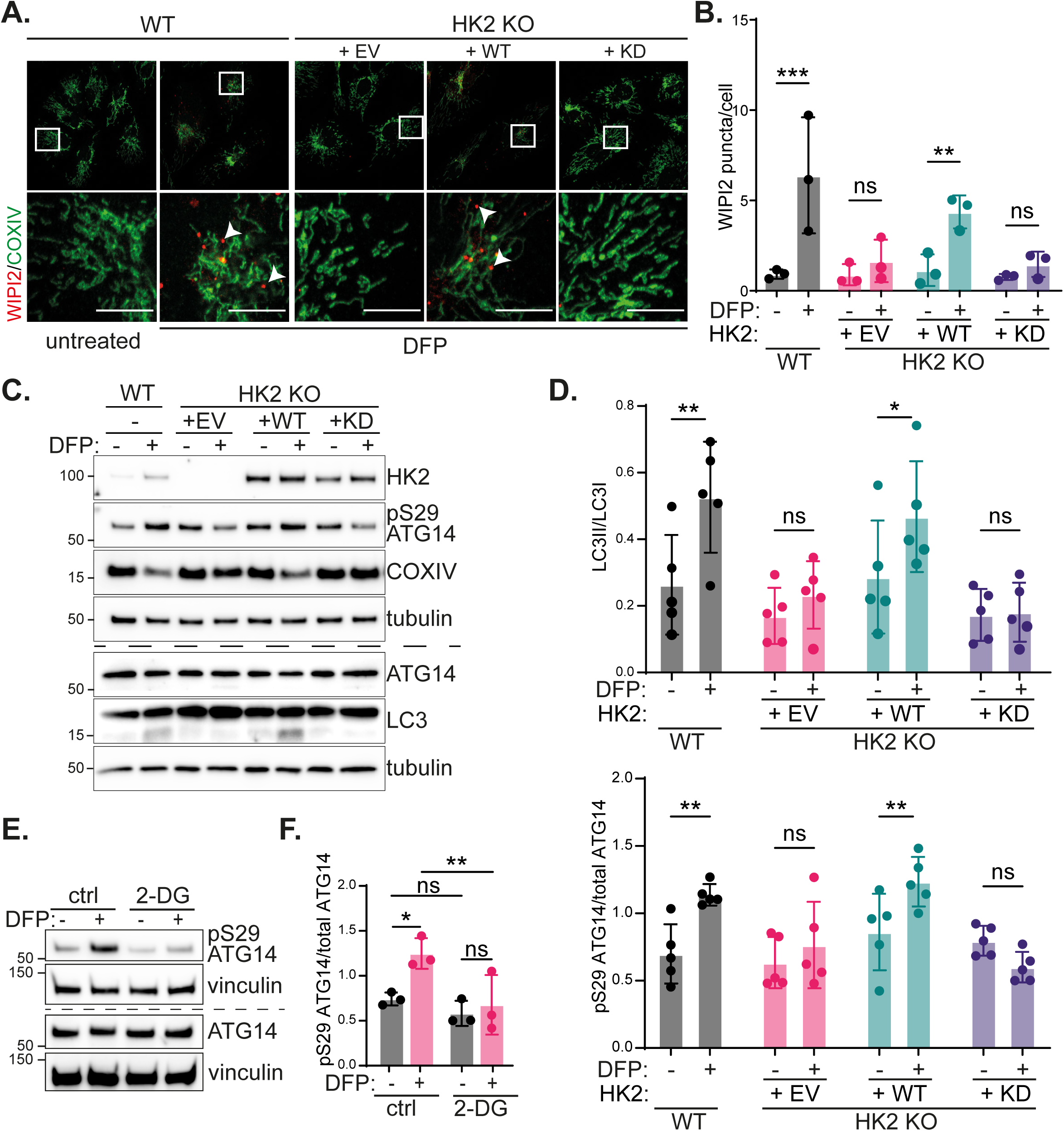
Hexokinase II kinase activity regulates ULK1 autophagosome initiation. **A**. Representative images of ARPE-19 WT or HK2 KO cells stably expressing HK2 constructs as indicated, stained for WIPI2 and COXIV. Cells were treated for 24 hours ± 1 mM DFP. Arrowheads indicate WIPI2 puncta. Scale bar = 10 µm. **B**. Quantification of A. n=3, two-way ANOVA followed by Tukey’s post-hoc test. **C**. Representative western blot of ARPE-19 WT or HK2 KO cells stably expressing HK2 constructs as indicated. Cells were treated for 24 hours ± 1 mM DFP. **D**. Quantification of C. n=5, two-way ANOVA followed by Tukey’s post-hoc test. **E**. Representative western blot of ARPE-19 cells treated for 24 hours ± 1 mM DFP in complete media or media containing 10 mM 2-DG. **F**. Quantification of E. n=3, two-way ANOVA followed by Fisher’s LSD post-hoc test.

Another feature of phagophore formation is the conjugation of phosphatidylethanolamine to ATG8 family members, such as LC3, by the ATG5-12-16L1 complex (Hanada *et al*, 2007), which is recruited via an interaction between WIPI2 and ATG16L1 (Dooley *et al*, 2014). ARPE-19 WT, HK2 KO + EV, HK2 KO + WT and HK2 KO + KD cells were treated with DFP for 24 hours before protein levels were assessed by western blot (Fig. 4C and D). The ratio of LC3II/LC3I significantly increased in both WT and HK2 KO + WT cells following DFP treatment (Fig. 4D). There was no such increase in HK2 KO + EV or HK2 KO + KD cells. This confirms that HK2 catalytic activity is required for initiation of phagophore formation in response to DFP treatment.

A key and essential signal of HIF1-mediated mitophagy is activation of the ULK1 kinase complex (Longo *et al*, 2024). Activation of the ULK1 complex, formed of ULK1, FIP200, ATG13 and ATG101 (Zachari & Ganley, 2017), results in phosphorylation of downstream targets such as ATG14, a member of the VPS34 (also referred to as PI3K) complex (Park *et al*, 2016; Wold *et al*, 2016). In WT cells, DFP treatment resulted in a significant increase in the phosphorylation of ATG14 at S29 (Fig. 4C and D), indicating activation of the ULK1 complex. This increase was blunted in HK2 KO + EV cells, however could be rescued by re-expression of WT, but not KD, HK2.

To confirm the relationship between glycolysis and ULK1 complex activity in a manner which did not rely on overexpression of exogenous protein, we turned again to the glucose analogue, 2-DG, which blocks glycolysis as previously described. Treatment of ARPE-19 WT cells with DFP in complete media resulted in a significant increase in the phosphorylation of ATG14 at S29 (Fig. 4E and F) indicating activation of the ULK1 complex. In media containing 2-DG, phosphorylation of ATG14 did not increase following DFP treatment (Fig. 4E and F), indicating that activation of the ULK1 complex in response to DFP is dependent on functional glycolysis.

### HK2 regulates ULK1 activity independently of mTOR or AMPK

We considered that one possible mechanism by which HK2 might impair ULK1 activity was by affecting formation of the ULK1 complex. Endogenous immunoprecipitation of ULK1 was performed in ARPE-19 HK2 KO cells expressing either an empty vector (+EV), HK2 WT (+WT) or kinase dead HK2 (+KD) (Fig. S3A). FIP200 and ATG13 were still associated with ULK1 in HK2 KO + EV and HK2 KO + KD cells, indicating that formation of the ULK1 complex is not dependent on HK2. Additionally, there was no indication that that the ULK1 complex could co-immunoprecipitate HK2, implying HK2 does not regulate ULK1 complex activity via a direct interaction. This complements our findings that loss of HK2 mitochondrial localisation has no impact on HIF1-dependent mitophagy (Fig. 2).

ULK1 activity is mediated by a number of upstream regulators, including the energy sensing kinase AMPK which is activated by an increase in ADP:ATP or AMP:ATP ratios. Classically, activation of AMPK is considered to suppress anabolic processes that consume ATP and activate catabolic processes that generate ATP, including autophagy (Hardie *et al*, 2012). Recently, however, research has shown that AMPK activation selectively blocks NIX-mediated mitophagy to maintain healthy mitochondria (Longo *et al*., 2024). We therefore wondered if an impairment to glycolysis might activate AMPK, resulting in inhibition of NIX-mediated mitophagy. WT and HK2 KO ARPE-19 cells were treated for 24 hours with BAY-3827, an inhibitor of AMPK (Fraguas Bringas *et al*, 2025; Lemos *et al*, 2021), with or without DFP to induce mitophagy (Fig. S3B and C). Even though BAY-3827 treatment inhibited AMPK activity, as seen by loss of phosphorylation at S556 on ULK1 (Egan *et al*, 2011), the level of DFP-induced mitophagy in HK2 KO cells was not restored to that of WT cells, implying that loss of HK2 does not impair mitophagy via activation of AMPK.

Another master regulator of ULK1 activity is the nutrient sensing kinase, mTOR, which phosphorylates ULK1 at S758 to negatively regulate ULK1 kinase activity under basal conditions (Kim *et al*, 2011). In experiments similar to those monitoring AMPK inhibition, cells were treated with a highly selective mTOR inhibitor, AZD8055 (Chresta *et al*, 2010) with or without DFP for 24 hours (Fig. S3D and E). We observed no change to ULK1 S758 phosphorylation between WT and HK2 KO cells under basal conditions. Treatment with AZD8055 reduced phosphorylation of ULK1 at S758 in both WT and HK2 KO cells, indicating successful inhibition of mTOR in both cell lines (Fig. S3D). Although AZD8055 treatment alone did not reduce levels of mitochondrial proteins (Fig. S3D), combined treatment of WT cells with both DFP and AZD8055 resulted in significantly potentiated degradation of mitochondrial proteins COXIV and HSP60, compared to DFP alone (Fig. S3E), indicating that mTOR activity can contribute to the regulation of mitophagy in WT cells. Despite this, as seen with BAY-3827, co-treatment of HK2 KO cells with DFP and AZD8055 did not restore mitophagy levels to that seen in WT cells, indicating there is still a significant mTOR-independent impairment in mitophagy.

### Hexokinase II is not required for bulk autophagy

We have found a requirement for the catalytic activity of HK2 in initiation of HIF-1-dependent mitophagy. This requirement appears to be at an early stage in autophagy initiation, involving activation of the ULK1 complex, but independent of the canonical ULK1 regulators mTOR and AMPK. As the ULK1 complex is a key regulator of autophagy in general, we wanted to examine whether the block in HIF1-dependent mitophagy was part of a larger global autophagy block.

To investigate the potential role of glycolysis, and more specifically HK2, in bulk autophagy, ARPE-19 WT and HK2 KO cells were cultured in Earle’s balanced salt solution (EBSS) for 2 hours to trigger amino acid starvation-induced autophagy. Cells were fixed and stained for WIPI2 and COXIV to allow visualisation of phagophore formation (Fig. 5A and B). Treatment with EBSS resulted in a significant increase in WIPI2 puncta in both WT and HK2 KO cells, with no significant difference between WT and HK2 KO. This indicates that loss of HK2 does not prevent phagophore initiation following EBSS treatment. Likewise, no difference in LC3 flux or ATG14 phosphorylation was observed by western blot (Fig. S4A and B). The requirement of HK2 is therefore mitophagy-specific and not representative of a global autophagy block.

**Figure 5.**
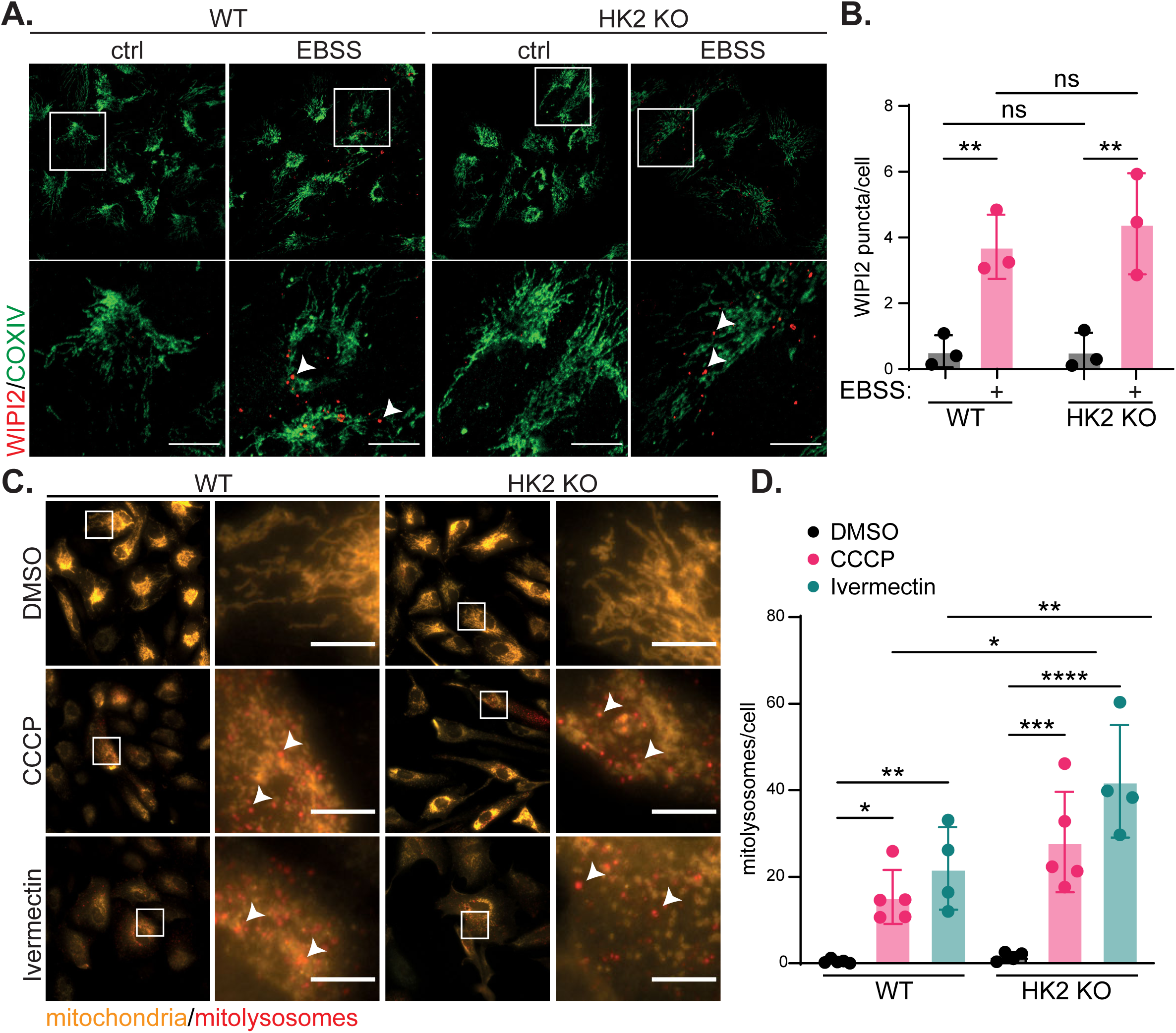
Hexokinase II is not essential for other autophagy pathways. **A**. Representative images of ARPE-19 WT or HK2 KO cells cultured in complete media or EBSS for 2 hours, stained for WIPI2 and COXIV. Arrowheads indicate WIPI2 puncta. Scale bar = 10 µm. **B**. Quantification of A. n=3, two-way ANOVA followed by Fisher’s LSD post-hoc test. **C**. Representative images of ARPE-19 *mito*-QC WT or HK2 KO cells treated for 24 hours ± 20 µM CCCP or 15 µM ivermectin (0.05% DMSO control in untreated cells). Arrowheads indicate mitolysosomes. Scale bar = 10 µm. **D**. Quantification of C. n=4-5, two-way ANOVA followed by Tukey’s post-hoc test.

### Hexokinase II is specifically required for HIF1-dependent mitophagy

The involvement of HK2 in DFP-induced mitophagy is clearly dependent on its catalytic activity, and therefore likely on glycolytic flux (as indicated by the block resulting from culture with 2-DG [Fig. 1D and E]). It has previously been shown that pushing cells to rely more heavily on oxidative phosphorylation by culture in galactose prevents induction of both HIF1- and damage-induced mitophagy (Allen *et al*., 2013; MacVicar & Lane, 2014; Van Laar *et al*, 2010). Damage-induced mitophagy can be triggered with compounds, such as CCCP and ivermectin, which cause mitochondrial depolarisation and induce mitophagy via mitochondrial ubiquitylation and recruitment of SLRs. CCCP induces PINK1/Parkin-dependent mitophagy (Kondapalli *et al*., 2012), while ivermectin mitophagy is independent of PINK1 and Parkin (Zachari *et al*, 2019). Previous data has shown that HIF1-dependent mitophagy acts independently of PINK1/Parkin (Allen *et al*., 2013; Zhao *et al*., 2020) and mitochondrial ubiquitylation (Wilhelm *et al*., 2022). Interestingly, HK2 has been implicated in PINK1/Parkin-dependent mitophagy by several groups, albeit with varying mechanisms proposed (Heo *et al*, 2019; Howden *et al*, 2025; McCoy *et al*, 2014; Tan *et al*., 2019; Thayer *et al*, 2026). We therefore wanted to examine whether the requirement for HK2 was shared across different mitophagy pathways.

ARPE-19 HK2 KO cells were treated with CCCP or ivermectin for 24 hours and mitophagy was examined by microscopy using the *mito*-QC reporter (Fig. 5C and D). Treatment of WT cells with CCCP or ivermectin resulted in a significant increase in mitolysosome number per cell, which was not impaired by loss of HK2 (Fig. 5C and D).

We examined the role of HK2 in CCCP-induced mitophagy further by western blot (Fig. S4C and D). PINK1 was stabilised following 24 hours of CCCP treatment in both WT and HK2 KO cells and a corresponding increase in phospho-ubiquitin was observed. Together, these data suggest that HK2 is not required for damage-induced mitophagy in our hands; this may be due to the use of Parkin overexpression in others’ work, or a cell type-dependent effect. This is discussed further below.

### Glycolytic capacity permits different mitophagy pathways

We wanted to better understand why culture of cells with galactose results in a block of both HIF1-dependent and damage-induced mitophagy, whilst HK2 KO only impairs the HIF1-dependent pathway. We pursued the hypothesis that there are different energy requirements for different autophagy pathways. Growth of cells in galactose negates ATP production from glycolysis and forces cells to rely on oxidative phosphorylation via glutaminolysis (Warburg, 1925). We have shown that HK1 is still present in ARPE-19 cells, regardless of HK2 status, implying these cells still can undergo glycolysis, albeit at a reduced rate. Therefore, loss of HK2 may not cause as severe a reduction in glycolytic ATP production as culturing cells in galactose. To examine this hypothesis, we generated a CRISPR/Cas9 KO of glucose 6-phosphate isomerase (GPI) in ARPE-19 cells. GPI follows HK2 in the glycolysis pathway to catalyse the conversion of glucose 6-phosphate into fructose 6-phosphate. As there are no other members of the GPI family, we expected that the effect on ATP production would be stronger than that in HK2 KO cells.

ARPE-19 GPI KO cells stably expressing either exogenous GPI WT (GPI KO + WT) or an empty vector control (GPI KO + EV) were generated. Cells were treated with DFP for 24 hours to stimulate mitophagy and cell lysates were then analyzed by western blot (Fig. 6A and B). While DFP treatment induced loss of the mitochondrial proteins OMI, COXIV, and HSP60 in cells expressing GPI, this was blocked in the GPI KO + EV cells, indicating inhibition of HIF1-dependent mitophagy.

**Figure 6.**
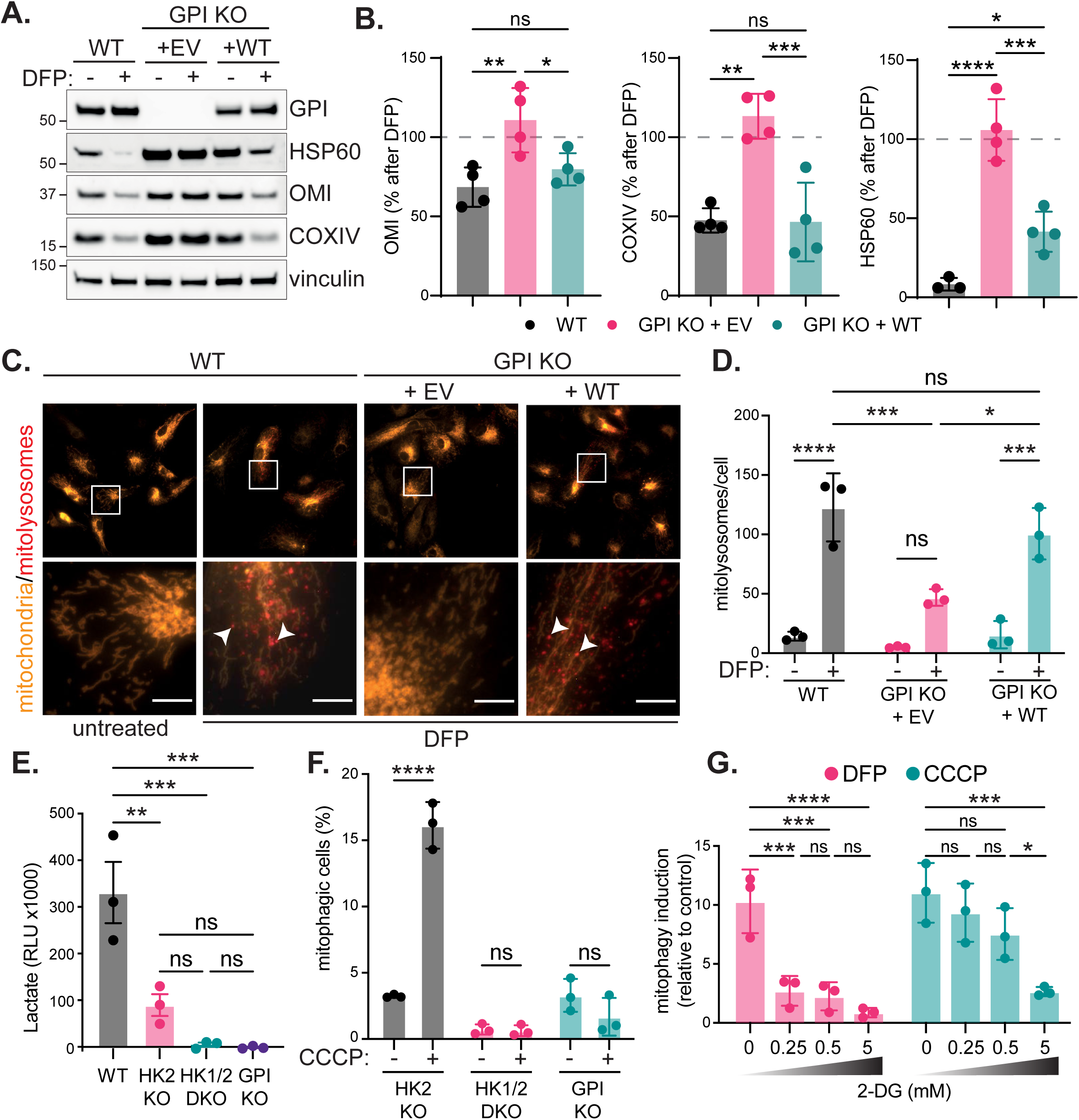
Glycolytic capacity differentially effects distinct mitophagy pathways. **A**. Representative western blot of ARPE-19 WT or GPI KO cells stably expressing constructs as indicated. Cells were treated for 24 hours ± 1 mM DFP. **B**. Quantification of A. Dotted line indicates 100%. n=4, one-way ANOVA followed by Tukey’s post-hoc test. **C**. Representative images of cells treated as in A, stably expressing the *mito*-QC reporter. Arrowheads indicate mitolysosomes. Scale bar = 10 µm. **D**. Quantification of C. n=3, two-way ANOVA followed by Tukey’s post-hoc test. **E**. Lactate-Glo^TM^ assay performed on cell culture supernatants from ARPE-19 WT, HK2 KO, HK1/2 DKO or GPI KO cells. n=3, one-way ANOVA followed by Tukey’s post-hoc test. **F**. ARPE-19 HK2 KO, HK1/2 DKO or GPI KO cells expressing the *mito*-QC reporter were treated with 20 µM CCCP for 24 hours and quantification of mitophagic cells was analysed by flow cytometry. n=3, two-way ANOVA followed by Sidak’s post-hoc test. **G**. ARPE-19 WT cells expressing the *mito*-QC reporter were cultured in DMEM/F-12 medium containing 2.5 mM glucose and treated with 1 mM DFP or 20 µM CCCP and increasing concentrations of 2-DG (0-5 mM) for 24 hours. Quantification of mitophagic cells was analysed by flow cytometry. n=3, two-way ANOVA followed by Sidak’s post-hoc test.

To confirm the requirement of GPI in DFP-induced mitophagy, we used *mito*-QC reporter-expressing WT, GPI KO + EV, and GPI KO + WT cells. Following DFP treatment for 24 hours, cells were fixed and mitophagy was assessed by microscopy (Fig. 6C and D). WT cells showed a significant increase in mitolysosomes following DFP treatment, indicating induction of mitophagy. In contrast, DFP failed to increase mitolysosome numbers in GPI KO + EV cells. Again, mitophagy was restored in GPI KO + WT cells, showing effects are specific to loss of GPI and not clonal.

To assess phagophore formation, ARPE-19 WT, GPI KO + EV, and GPI KO + WT cells were treated with DFP (24 hours) or EBSS (2 hours), fixed, and stained for WIPI2 and COXIV (Fig. S5A and B). Of note, GPI KO + EV cells have an elevated number of WIPI2 puncta in basal conditions compared to WT and this is partially rescued by re-expression of GPI. This may reflect the increased mitochondrial content in these cells (which can be seen in Fig. 6A) or may indicate enhanced cellular stress under basal conditions. Treatment with DFP resulted in a significant increase in WIPI2 puncta in GPI-expressing cells but not in GPI KO + EV cells, indicating that GPI, like HK2, is required for phagophore formation in HIF1-dependent mitophagy. In response to EBSS treatment, all cell lines showed a significant increase in WIPI2 puncta, suggesting that GPI, like HK2, is not required for general autophagy.

Since DFP-induced mitophagy, but not general autophagy, was impaired in GPI KO cells, we wanted to examine whether these cells were still competent for damage-induced mitophagy pathways, as with HK2 KO cells. GPI KO cells were therefore treated with CCCP to stimulate damage-induced mitophagy. Surprisingly, unlike HK2 KO cells, GPI KO cells showed poor tolerance of mitochondrial damage resulting in high levels of cell death (discussed later; see Fig. S5E). We wondered if the intolerance of GPI KO cells to CCCP treatment might reflect an increased dependence on mitochondrial respiration, meaning that cells are unable to survive severe mitochondrial depolarization/damage. Given this, we reasoned that HK1/2 double KO (HK1/2 DKO) cells would have reduced glycolytic capacity compared to HK2 KO cells and might therefore behave more similarly to GPI KO cells. To test this hypothesis, we used CRISPR/Cas9 gene editing to generate ARPE-19 HK1/2 DKO cells. As expected, HK1/2 DKO cells were deficient in DFP-induced mitophagy, as assessed by western blot (Fig. S5C and D).

In order to assay the levels of cell death following CCCP treatment in these different cell lines, ARPE-19 HK2 KO, HK1/2 DKO, and GPI KO cells were stained with DAPI, which binds to DNA only in dead or dying cells, before being analyzed by flow cytometry (Fig. S5E). HK2 KO cells showed no increase in cell death following CCCP treatment for 24 hours. In contrast, cell death was significantly enhanced in both HK1/2 DKO cells and GPI KO cells following CCCP treatment, supporting their increased sensitivity to mitochondrial damage.

We predicted that glycolytic flux would be more severely impacted in HK1/2 DKO and GPI KO cells compared to HK2 KO cells, which could help explain the increased cell death observed upon mitochondrial depolarization. To confirm this, we measured lactate levels in cell culture media as a proxy for glycolytic flux (TeSlaa & Teitell, 2014) (Fig. 6E). HK2 KO cells showed a ∼ 70% reduction in lactate production compared to WT cells, whereas HK1/2 DKO and GPI KO cells had negligible levels of lactate, representing a complete loss of glycolytic flux and confirming our prediction.

We next compared the mitophagy response of these different cell lines to CCCP using the *mito*-QC reporter and flow cytometry (Fig. 6F). As previously (Fig. 5C and D), mitophagy was induced in HK2 KO cells in response to CCCP. However, neither HK1/2 DKO nor GPI KO cells showed a mitophagic response. HK1/2 DKO and GPI KO cells therefore have a block in the damage-induced mitophagy pathway, which correlates with a more severe genetic impairment in glycolysis.

Our genetic manipulations show that both HIF1-dependent mitophagy and damage-induced mitophagy have an absolute requirement for a functional glycolytic pathway. However, given the differential response of these pathways to HK2 loss alone, it appears the HIF1-dependent pathway is more sensitive to glycolytic perturbations. To confirm this, we again turned to 2-DG as an inhibitor of glycolytic flux. We reasoned that if the HIF1 pathway and the damage-induced pathway of mitophagy have different glycolytic requirements, then we would see a concentration of 2-DG which blocked DFP-induced mitophagy but not CCCP-induced mitophagy. ARPE-19 WT cells expressing the *mito*-QC reporter were cultured in media with increasing concentrations of 2-DG added to block glycolysis as previously described. Cells were treated with either CCCP or DFP for 24 hours before mitophagy was analysed by flow cytometry (Fig. 6G). At 0.25 mM 2-DG, there was a significant reduction in DFP-induced mitophagy, which was not further enhanced by higher 2-DG concentrations. This indicates that 0.25 mM 2-DG is sufficient to block DFP-induced mitophagy. In contrast, neither 0.25 mM nor 0.5 mM 2-DG failed to significantly impair CCCP-induced mitophagy. It took a concentration of 5 mM 2-DG to impair CCCP-induced mitophagy. Therefore, these distinct mitophagy pathways have a differential requirement for glycolysis.

## DISCUSSION

In this study we found that the metabolic state of a cell feeds back to regulate its mitochondrial turnover, and that it does so in a pathway-specific manner. HK2, the HIF1-regulated enzyme catalyzing the first committed step of glycolysis, is required for HIF1-dependent mitophagy, and this requirement depends on its catalytic activity rather than its localization at the outer mitochondrial membrane. Loss of HK2 blocks mitophagy at an early stage, before phagophore formation, and is accompanied by a failure to activate the ULK1 complex. The requirement is selective: bulk autophagy induced by amino acid starvation is unaffected, as is mitophagy induced by mitochondrial depolarization. By combining this with a more severe genetic block in glycolysis, we find that the damage-induced pathway is not indifferent to glycolysis but simply more tolerant of its loss. We therefore propose that different mitophagy pathways operate with distinct glycolytic thresholds.

HK2 has been linked to glucose-starvation autophagy, where it is thought to interact directly with mTOR (Roberts *et al*, 2014). However, previous data suggest that HIF1-dependent mitophagy is independent of mTOR activity (Montava Garriga, 2019; Rodger, 2016), and this is consistent with our observation that mTOR inhibition with AZD8055 does not restore mitophagy in HK2 KO cells. HK2 has also been linked to PINK1/Parkin-dependent mitophagy, in which HK2 is thought to alter the localization of Parkin to depolarized mitochondria (Tan *et al*., 2019), and there is a proposed interaction with PINK1 that scaffolds a supercomplex at the outer mitochondrial membrane to enhance Parkin recruitment (Heo *et al*., 2019; Howden *et al*., 2025; McCoy *et al*., 2014). Since we and others have shown that HIF1-dependent mitophagy is independent of the PINK1/Parkin pathway (Allen *et al*., 2013; Zhao *et al*., 2020), we wondered whether HK2, and indeed glycolysis as a whole, might play a different role in this pathway. Our data argue that it does. The N-terminal truncation mutant, which cannot bind the outer mitochondrial membrane, rescued DFP-induced mitophagy as efficiently as wild-type HK2, whereas the kinase-dead mutant did not rescue at all. Whatever scaffolding functions HK2 performs at the mitochondrial surface, they are dispensable for HIF1-dependent mitophagy; what matters is glucose phosphorylation.

This conclusion is strengthened by the recent work of Thayer and colleagues (Thayer *et al*., 2026), who identified HK2 alongside four other glycolytic enzymes, spanning both the early and late phases of the pathway, as facilitators of PINK1/Parkin activation. Thus pointing to glycolytic ATP production as the critical requirement. In their hands, glycolytic ATP is needed to support the PINK1 synthesis on which the damage pathway depends, explaining why depolarization-induced mitophagy ultimately fails when glycolysis is lost. It also explains why we see no requirement for HK2 alone in CCCP- or ivermectin-induced mitophagy: ARPE-19 cells retain HK1, and the residual flux in HK2 KO cells, around 30% of WT as judged by lactate production, is evidently sufficient to sustain PINK1 stabilisation and ubiquitin S65 phosphorylation. Only when glycolytic flux is abolished, in HK1/2 DKO or GPI KO cells, is the damage-induced pathway blocked. The difference between our data and reports of an HK2 requirement in PINK1/Parkin mitophagy (Heo *et al*., 2019; Howden *et al*., 2025; McCoy *et al*., 2014; Tan *et al*., 2019) may therefore be quantitative rather than qualitative, reflecting how much glycolytic capacity remains in a given cell type, and whether Parkin is overexpressed. A complementary picture emerges at the other end of the pathway. In an accompanying study from our lab (Barron *et al*, 2026), we find that pyruvate kinase, which catalyses the final and rate-limiting step of glycolysis, is also required for HIF1-mediated mitophagy, again through its catalytic activity, at the level of ULK1 recruitment and activation, and again without affecting damage-induced mitophagy or bulk autophagy. That two enzymes at opposite ends of glycolysis are each required for the same step of the same pathway, makes it unlikely that either is acting through an isoform-specific moonlighting function and favours flux itself as the signal. There is, however, an instructive difference between the two. Loss of pyruvate kinase activates AMPK and increases inhibitory phosphorylation of ULK1 at S556, and AMPK inhibition partially restores mitophagy in those cells (Barron *et al*., 2026). In contrast, inhibition of AMPK with BAY-3827 did not restore mitophagy in HK2 KO cells, implying that the block we describe here is not simply an energy-stress response. This may be a direct consequence of where in the pathway each enzyme sits. Pyruvate kinase catalyses the terminal ATP-generating reaction, so its loss is expected to lower cellular ATP and engage AMPK, whereas the hexokinase step consumes ATP, and its loss may restrict flux and the supply of downstream intermediates without a comparable fall in ATP charge. Given that AMPK selectively restrains BNIP3/NIX-mediated mitophagy (Longo *et al*., 2024), and that AMPK activation is sufficient to suppress the excessive mitophagy caused by FBXL4 loss (Bishnu *et al*, 2026), it is notable that this pathway can also be shut down upstream of, and independently of, AMPK. How the ULK1 complex senses glycolytic flux in this second, AMPK- and mTOR-independent manner remains the central open question raised by this work. We found no evidence that HK2 associates with the ULK1 complex, nor that complex assembly requires HK2, so the signal is likely to be metabolic rather than a direct protein-protein interaction. Local ATP supply at the site of phagophore formation, the abundance of a specific glycolytic intermediate, or a flux-dependent post-translational modification of an ULK1 complex component are all plausible and are not mutually exclusive. Metabolomic analysis combined with isotope tracing in these cell lines should help to distinguish between them.

One aspect of our data that we interpret with some caution is the reduction in DFP-induced HIF1α, NIX and BNIP3 levels in HK2 KO cells. This would be consistent with a feed-forward arrangement in which HK2 activity sustains HIF1 signalling, which in turn drives HK2 expression, and it is tempting to connect it to the reported ability of glycolytic enzymes to influence HIF1-dependent transcription (Grandjean *et al*, 2016). However, the equivalent experiment under hypoxia showed no such reduction, and the degree of mitophagy block in 2-DG-treated cells was comparable to that in HK2 KO cells despite a much smaller effect on receptor levels. We therefore do not think that reduced receptor expression accounts for the mitophagy phenotype, although it may contribute in the context of iron chelation. Our HIF1α KO data support the view that DFP-induced mitophagy requires HIF1 (Zhao *et al*., 2020), and the co-expression experiments offer a straightforward reading of what HIF1 contributes: expression of NIX or HK2 alone produced only a modest increase in mitophagy, but the two together were strongly synergistic in cells lacking HIF1α entirely. In other words, HIF1 does not simply install a mitophagy receptor; it simultaneously provides the glycolytic capacity that makes the use of that receptor affordable. This may also help to reconcile the varying extent to which DFP- and hypoxia-induced mitophagy have been reported to depend on BNIP3 and NIX in different systems, since receptor levels and glycolytic capacity will differ between cell types and will both be limiting.

This framework has a certain logic to it when one considers what each pathway is for. HIF1-dependent mitophagy removes functional, well-coupled mitochondria as part of a programmed switch towards glycolysis, and a cell should only commit to this if it can already meet its energy demands without them; a glycolytic checkpoint on initiation is a reasonable safeguard. Damage-induced mitophagy, by contrast, acts on mitochondria that have already lost their membrane potential and are no longer contributing to ATP production. Here, failure to degrade is itself hazardous, so it makes sense for this pathway to persist until glycolysis fails altogether. The cell death we observed in HK1/2 DKO and GPI KO cells following CCCP treatment illustrates the other side of this: cells that cannot make ATP glycolytically cannot survive the loss of mitochondrial function long enough to clear the damaged organelles, and mitophagy is lost along with viability.

Finally, these findings have implications wherever mitochondrial content and metabolic state are coupled. Programmed mitophagy accompanies the glycolytic switch during retinal ganglion cell and cardiomyoblast differentiation (Esteban-Martínez *et al*., 2017; Zhao *et al*., 2020), and our data predict that the glycolytic arm of the HIF1 response is not merely a parallel adaptation but a prerequisite for the mitochondrial clearance that accompanies it. In the hypoxic tumour microenvironment, where HIF1 drives both glycolysis and mitophagy receptor expression (Burns & Manda, 2017; Semenza, 2013; Warburg, 1925), the same coupling may allow mitochondrial content to be tuned to the available glycolytic capacity. Conversely, a pathway that can be selectively disabled by limiting glycolytic flux may offer more than one point of therapeutic entry for treatments of diseases caused by excessive BNIP3/NIX-dependent mitophagy, such as Mitochondrial DNA Depletion Syndrome 13 (Cao *et al*., 2023; Chen *et al*., 2023; Elcocks *et al*., 2023; Nguyen-Dien *et al*., 2023), which is already known to be restrained by AMPK (Bishnu *et al*., 2026; Longo *et al*., 2024). More broadly, our data argue that the energetic state of a cell should be regarded as an input to the mitophagy machinery rather than only as its output.

## METHODS

### Antibodies

Primary antibodies used were as follows: anti-ATG13 (Sigma SAB4200100, 1:1,00 for WB), anti-ATG14 (CST #96752, 1:1,000 for WB), anti-ATG14 phospho-S29 (CST #92340, 1:1,000 for WB), anti-ATPB (Abcam ab14730, 1:1,000 for WB or 1:500 for IF), anti-BNIP3 (CST #44060, 1:1,000 for WB), anti-COXIV (CST #4850S, 1:2,000 for WB or 1:500 for IF), anti-FIP200 (Proteintech #10043-2-AP, 1:1,000 for WB), anti-GAPDH (Proteintech #60004-1-1g, 1:10,000 for WB), anti-GPI (Abcam ab66340, 1:1,000 for WB), anti-HIF1α (R&D systems MAB1536, 1:1,000 for WB), anti-HK1 (CST #2804, 1:1,000 for WB), anti-HK2 (CST #2867S, 1:1,000 for WB or 1:500 for IF), anti-HSP60 (CST #4870S, 1:1,000 for WB), anti-LC3A/B (CST #4108S, 1:1,000 for WB), anti-NIX (CST #12396S, 1:1,000 for WB or 1:500 for IF), anti-OMI (MRC PPU Reagents and Services, University of Dundee, 1:500 for WB), anti-PINK1 (CST #6946T, 1:1000 for WB), anti-α-tubulin (Proteintech #6603-1-1g, 1:10,000 for WB), anti-ubiquitin FK2 (Enzo life sciences BML-PW8810-0, 1:,1000 for WB), anti-ubiquitin phospho-S65 (CST #62802S, 1:1,000 for WB), anti-ULK1 (CST #8054S, 1:1,000 for WB or 1:200 for IF), anti-ULK1 phospho-S555/6 (CST #5869S, 1:1,000 for WB), anti-ULK1 phospho-S757/8 (CST #6888S, 1:1,000 for WB), anti-vinculin (Abcam ab129002, 1:10,000 for WB) and anti-WIPI2 (Bio-Rad MCA5780GA, 1:500 for IF).

Secondary antibodies used for Western blot were as follows: goat anti-rabbit IgG (H+L) HRP conjugate, goat anti-mouse IgG (H+L) HRP conjugate and donkey anti-sheep IgG (H+L) HRP conjugate from Thermo Scientific (#31460, #31430, #A16041 respectively, all at 1:2,000 for WB). Secondary antibodies used for immunofluorescence were as follows: goat anti-rabbit AF488, goat anti-rabbit AF594, goat anti-mouse AF488 and goat anti-mouse AF594 from Thermo Scientific (#A11008, #A11012, #A21121 and #A11005 respectively, all at 1:500 for IF).

### Cell culture and transfections

ARPE-19 (ATCC, CRL-2302) cells were maintained in a 1:1 DMEM/F-12 nutrient mix (Thermo Scientific) containing 10-15% (v/v) FBS, 2 mM L-glutamine and 100 U/ml penicillin-streptomycin. For generation of virus, HEK-293FT cells were maintained in DMEM containing 10% (v/v) FBS, 2 mM L-glutamine and 100 U/ml penicillin-streptomycin. All cell lines were grown at 37°C with 5% CO_2_ in a water-saturated incubator. For hypoxia treatment, ARPE-19 cells were grown at 37°C with 1% O_2_ and 5% CO_2_ in a water-saturated incubator (Ruskinn Baker Invivo_2_ 300) for 2 days.

Where indicated, cells were treated with 1 mM DFP (Sigma #379409), 50 nM Bafilomycin A1 (Enzo BML-CM110), 20 μM CCCP (Sigma C2759), 15 μM ivermectin (Sigma I8898), 1 μM MRT68921 (MRC PPU Reagents and Services), 10 μM AZD8055 (MRC PPU Reagents and Services, University of Dundee), 0.25 mM-10 mM 2-deoxyglucose (Sigma D6134), or 5 μM BAY-3827 for the time indicated. For amino acid starvation, cells were incubated in EBSS (Gibco 24010043) for 2 or 4 hours, as stated in the relevant figure.

Stable cell lines were generated by retroviral infection. HEK293-FT cells were transfected at 60% confluency using X-tremeGENE 9 DNA transfection reagent (Roche) or polyethylenimine/PEI (1 mg/ml in 50 mM HEPES, pH 7.4) in a 3:1 ratio with the cDNA of interest, GAG/POL, and VSVG vectors (Clontech). Virus was harvested 48 hours after transfection and filtered through a 0.45 μm filter. Cells were infected with virus along with polybrene (10 μg/ml) for 48 hours. Cells were selected with growth media containing either puromycin (2 μg/ml, Sigma) or hygromycin (800 μg/ml, Source Bioscience) until all control cells had died.

ARPE-19 knockout cell lines were generated using CRISPR/Cas9 gene editing. Guide RNA was designed by Thomas McCartney, MRC PPU Reagents and Services. Plasmids containing Cas9 and the guide RNA was transfected into cells using GeneJuice (Sigma) according to manufacturer’s guidelines. Cells were selected using puromycin (2 μg/ml, Sigma) for 48 hours. Clones were obtained by serial dilution and knockout confirmed by western blot and RT-qPCR.

### Plasmids

Vectors were generated by MRC PPU Reagents and Services, University of Dundee. All plasmids are available at https://mrcppureagents.dundee.ac.uk/.

| **Construct** | **DU Reference Number** |
|---|---|
| pQCXIP-empty | 55679 |
| pQCXIP FLAG | 69944 |
| pQCXIP-HK2 WT | 55639 |
| pQCXIP-HK2 ΔN | 55884 |
| pQCXIP-HK2 kinase dead (KD) | 55869 |
| pQCXIP FLAG BNIP3L/NIX | 55688 |
| pBABE-empty | 33769 |
| Mito-QC: pBABE-mCherry-GFP-FIS1<sup>101-152</sup> | 40799/55502 |
| pBABE-GPI | 72708 |
| pBABE-FLAG-NIX | 55603/49760 |

### Western blotting

Cells were lysed using ice-cold NP-40 based lysis buffer (50 mM HEPES pH 7.4, 150 mM NaCl, 1 mM EDTA, 10% (v/v) glycerol, 0.5% (v/v) NP-40) or RIPA lysis buffer (50 mM Tris-HCl pH 7.4, 150 mM NaCl, 1 mM EDTA, 0.1% SDS, 1% sodium deoxycholate, 1% NP-40) supplemented with cOmplete, EDTA-free Protease Inhibitor Cocktail (Roche) and phosphatase inhibitor cocktail (115 mM sodium molybdate, 400 mM sodium tartrate dihydrate, 1M β-glycerophosphoric acid disodium salt pentahydrate, 100 mM sodium fluoride, 100 mM activated sodium orthovanadate). Protein concentration was determined by Bradford assay or BCA protein quantification (Pierce BCA Protein Assay Kit, #23227) and equal amounts of protein, typically 10 μg, were resolved on homemade Bis-Tris 6-14% gradient gels, transferred to nitrocellulose membrane (0.45 μM, Amersham Protan), or Tris-HCl gels and transferred onto PVDF membranes (Millipore Immobilon-P, 0.45 μm, #1034466) and blocked in 5% milk in TBS/Tween-20. Membranes were incubated overnight with primary antibody at 4°C. After primary antibody incubation, membranes were washed in TBS/Tween-20 before incubation with HRP-conjugated secondary anitbodies for 1 hour at room temperature. Chemiluminescence was detected by incubation with ECL (Biorad, Clarity Western ECL substrate) and imaging with a Biorad Chemidoc imager.

### Immunofluorescence

Cells were seeded onto #1.5 sterile glass coverslips in 24-well plates. For fixation, cells were washed with PBS then incubated with 3.7% (w/v) PFA for 20 minutes at room temperature. Fixation was quenched by washing with 10 mM HEPES/DMEM followed by incubation for 10 minutes. Cells were permeabilised with 0.2% (v/v) NP-40/PBS for 3-5 minutes at room temperature then blocked in 1% BSA/PBS (w/v) for 30 minutes. Coverslips were incubated with primary antibody in blocking buffer for 2 hours at 37°C, washed with 1% BSA/PBS, and then incubated with secondary antibodies for 1 hour at room temperature. For cells expressing the *mito-*QC reporter, coverslips were mounted following fixation, without permeabilization or blocking. Coverslips were mounted onto slides in ProLong Glass (Invitrogen). Microscopy imaging of the *mito*-QC reporter was performed with a Nikon Eclipse Ti widefield microscope (Plan Apo Lambda 40x or 60x Oil Ph3 DM) while imaging of WIPI2 puncta and HK2 was performed with a Zeiss LSM880 Airyscan Confocal Scanning microscope (ZEISS, 63x objective, NA 1.4). Images were processed with ImageJ.

### Microscopy analysis

*mito*-QC images were analyzed using FIJI utilising the mito-QC macro as detailed in (Montava-Garriga *et al*., 2020). Approximately 50 cells per condition were analyzed. WIPI2 puncta were counted manually; approximately 30 cells per condition were analyzed. Co-localisation of HK2 and ATPB was performed in Volocity (Quorum). In brief, noise was first removed from all channels. The “find objects” command was then used; an intensity threshold was set to detect the ATPB signal in the red channel, and HK2 signal in the green channel. The “intersect” command was used to identify areas where both red and green signal were above threshold. Finally, the “measure” command was used to calculate the area of intersection. The results are shown as percentage of HK2 overlapping with ATPB.

### Flow cytometry analysis

4 ×10^5^ cells were seeded in a 6 cm dish. Cells that did not express the *mito*-QC reporter were used as a negative control. To harvest, cells were washed once with PBS and then detached from the plate by addition of 500 μl 0.05% trypsin/EDTA. Cells were resuspended in 2 ml DPBS and pelleted for 3 minutes at 1,200 rpm before the supernatant was aspirated. Cells were resuspended in 250 μl DPBS and fixed by incubation with 1 ml 3.7% (w/v) PFA for 30 minutes. Fixation was quenched by the addition of 2 ml PBS, and cells were again pelleted for 3 minutes at 1,200 rpm. The supernatant was aspirated, and cells were resuspended in 300 μl flow cytometry buffer. Samples were analyzed using an LSR Fortessa (BD Life Sciences) with approximately 5 ×10^4^ events being recorded per sample. GFP and mCherry signals were detected using 488 nm and 561 nm excitation lasers, respectively. Samples were subsequently analyzed using FlowJo^TM^v10 (BD Life Sciences). First, the sample was gated for the cell population using the FSC-A and SSC-A axes. This population was then further gated for single cells based on the FSC-W and FSC-A axes. *mito*-QC negative cells were removed from analyses by gating on the GFP and mCherry channels based on the negative control cells. This gate was applied to all samples without alteration. The mitophagic population was defined by a gate drawn in the GFP and mCherry channels in a control sample (i.e., untreated) such that there was approximately 7% of mitophagic cells. This gate was also applied to all samples without alteration. Note: For Fig. 6F and 6G. cells were analysed by flow cytometry without fixation. For these experiments, gating was performed such that there were approximately 3% mitophagic cells under control conditions.

### Cell death and mitophagy assay

For cell death and mitophagy assays, cells were plated with 2 ×10^5^ cells/6-well and cultured for 24 hours. Cells were then treated with 20 µM CCCP for another 24 hours before harvesting for DAPI (5 µg/ml, Catalog number 62248, Thermo Scientific) staining in 2% FBS-DPBS without fixation and flow cytometry detection (BD, LSR Fortessa). GFP, mCherry and DAPI signals were detected using 488 nm, 561 nm and 405 nm excitation lasers, respectively.

### Lactate measurement using the Lactate-Glo™ assay

Culture supernatants were collected from ARPE-19 WT, HK2-KO, HK1/2 DKO and GPI-KO cells grown in complete DMEM/F-12 medium. Samples were centrifuged at 1,100 *g* for 10 min to remove cell debris and then supernatants were stored at −20℃ until use. Lactate levels in culture supernatants were measured using the Lactate-Glo™ assay (Promega, #J5021) according to manufacturer’s instructions. Culture supernatants and complete DMEM/F-12 medium (medium control) were diluted 1:100 in DPBS. A 50 µM lactate working standard and DPBS were used as the standard and blank control, respectively. Diluted samples, standards, and controls (50 µl per well) were transferred into a white 96-well plate (PerkinElmer OptiPlate-96, #600529). 50 µl of detection reagent was added to each well before vortexing the plate, which was kept protected from light, at medium speed for 30-60s. Luminescence was measured (four measurement cycles, 10 min intervals, no initial delay) using a BMG microplate reader with the 96/384 aperture enabled to minimise well-to-well crosstalk. Luminescence data was analysed using MARS Data Analysis Software (BMG Labtech).

### Glycolytic metabolite measurement

Cells were washed three times with ice-cold PBS. Intracellular metabolites were extracted, in triplicate, by adding a volume equivalent to 1×10^6^ cells/ml with cold extraction solution (methanol, acetonitrile, and water 5:3:2) and incubating the plate on a rocking shaker for 5 min at 4°C. The intracellular extract was centrifuged at 16,100 x g for 10 min at 4°C and the supernatants were transferred into HPLC vials and stored at −80°C until LC-MS analysis. For LC-MS analysis, a Q Exactive Orbitrap mass spectrometer (Thermo Scientific) was used together with a Thermo Ultimate 3000 HPLC system. The HPLC setup consisted of a ZIC-pHILIC column (SeQuant, 150 x 2.1 mm, 5 µm, Merck KGaA), with a ZIC-pHILIC guard column (SeQuant, 20 x 2.1 mm) and an initial mobile phase of 20% 20 mM ammonium carbonate, pH 9.4, and 80% acetonitrile. Cell and media extracts (5 µl) were injected, and metabolites were separated over a 15 min mobile phase gradient, decreasing the acetonitrile content to 20%, at a flow rate of 200 μl/min and a column temperature of 45°C. The total analysis time was 23 min. All metabolites were detected across a mass range of 75-1000 m/z using the Q Exactive mass spectrometer at a resolution of 35,000 (at 200 m/z), with electrospray (ESI) ionization and polarity switching to enable both positive and negative ions to be determined in the same run. Lock masses were used and the mass accuracy obtained for all metabolites was below 5 ppm. Data were acquired with Thermo Xcalibur software.

The peak areas of different metabolites were determined using Thermo TraceFinder software where metabolites were identified by the exact mass of the singly charged ion and by known retention time on the HPLC column. Commercial standards of all metabolites detected had been analyzed previously on this LC-MS system with the pHILIC column. Intracellular metabolites were normalized to protein content of the cells, measured at the end of the experiment by the Lowry assay.

### Endogenous ULK1 immunoprecipitation

Cells were lysed in the same manner as for western blotting using NP-40 lysis buffer and protein concentration was determined using Bradford assay. 600 μg of lysate was incubated with 5 μg of ULK1 antibody (MRC PPU Reagents and Services, University of Dundee, #S867C) for 2 hours at 4°C on a rotor (25 rpm). 20 μl of Protein G sepharose beads (MRC-PPU Reagents and Services) was added to the antibody-lysate mixture and incubated for a further 2 hours at 4°C in a rotor (25 rpm). Following incubation, beads were separated by centrifugation and washed with NP-40 lysis buffer. Proteins were eluted using 45 μl of 2X LDS (Life technologies, #NP0007) and heating at 95°C for 5 minutes. Eluates were passed through a Spin-X column (Sigma, #CLS8162) to remove beads.

### Statistics

Statistical analysis was performed using unpaired Student’s t-test or analysis of variance (ANOVA), dependent on the number of comparisons/variables. For ANOVA, post-hoc tests were performed as specified in figure legends. All statistical analysis and data presentation was performed using Prism (GraphPad). n number indicated describes the number of biological repeats. In all cases mean ± SD is shown. ns p ≥ 0.05, * p < 0.05, ** p < 0.01, *** p < 0.001, **** p < 0.0001.

## ACKNOWLEDGEMENTS

The authors would like to thank Dr Gillian Mackay (formally of the Beatson Institute for Cancer Research, Glasgow) for carrying out the glycolysis metabolomics; MRC PPU Reagents & Services, for help with plasmid generation; Dr Thomas Macartney, for designing CRISPR/Cas9 strategies; and former lab members Dr Alice Nardin, for the generation of the original ARPE-19 HK2 KO line, together with Dr Catherine Rodger for their foundational work on the HK2 project. This work was funded by a grant to IGG from the Medical Research Council, UK (MC_UU_00038/2).

## Supplementary Figure Legends

**Figure S1.**
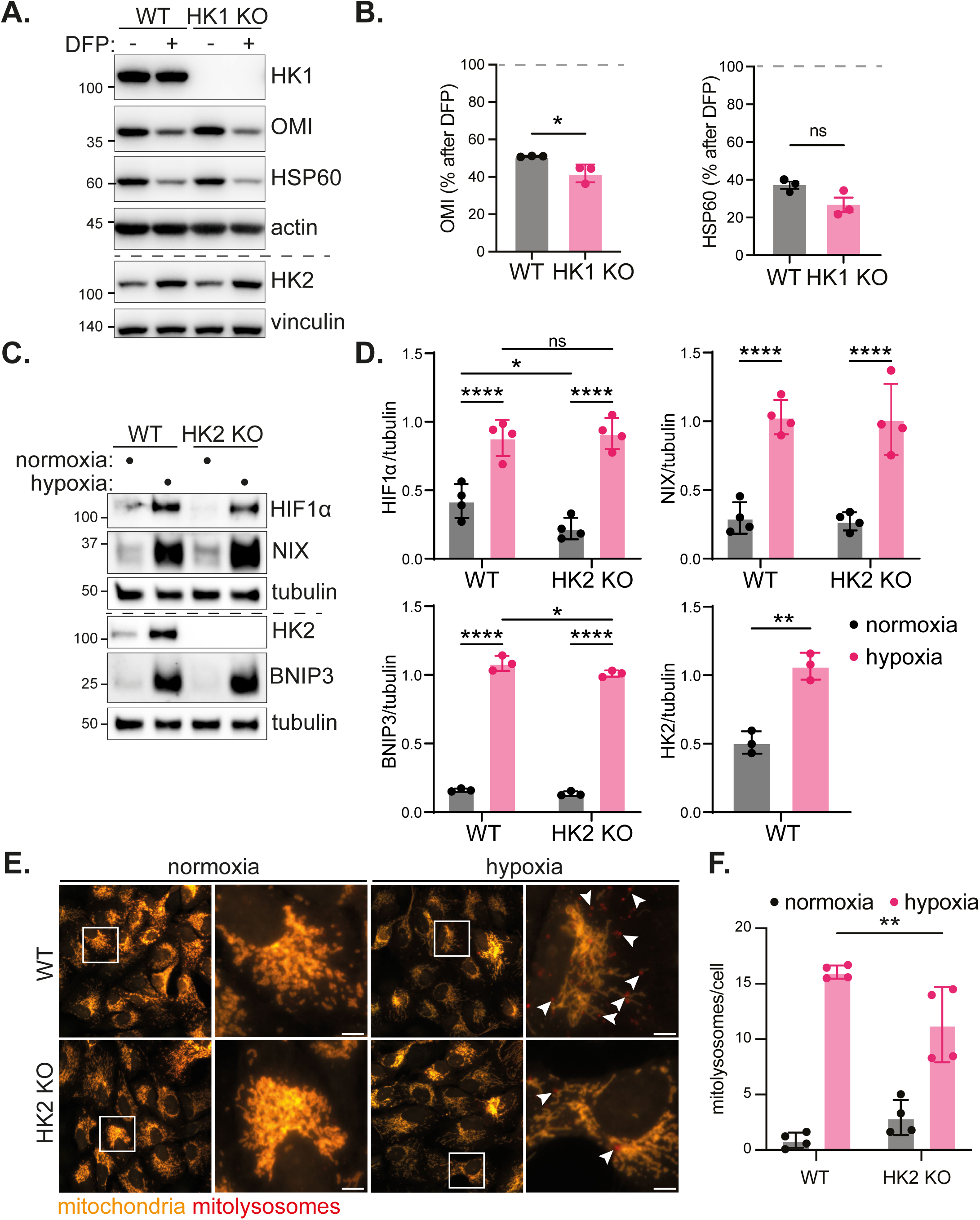
HIF1-dependent mitophagy requires Hexokinase II but not I. **A**. Representative western blot of ARPE-19 WT or HK1 KO cells treated for 24 hours ± 1 mM DFP. **B**. Quantification of A. Dotted line indicates 100%. n=3, Student’s t-test. **C**. Representative western blot of ARPE-19 WT or HK2 KO cells in normoxia or hypoxia for 48 hours. **D**. Quantification of C. n=3-4, two-way ANOVA followed by Fisher’s LSD post-hoc test. Student’s t-test for HK2 quantification. **E**. Representative images of ARPE-19 WT or HK2 KO cells stably expressing the *mito*-QC reporter and cultured under normoxic or hypoxic conditions for 48 hours. Red only puncta (arrowheads) indicate mitolysosomes. Scale bar = 5 µm. **F**. Quantification of E. n=4, two-way ANOVA followed by Sidak’s post-hoc test.

**Figure S2.**
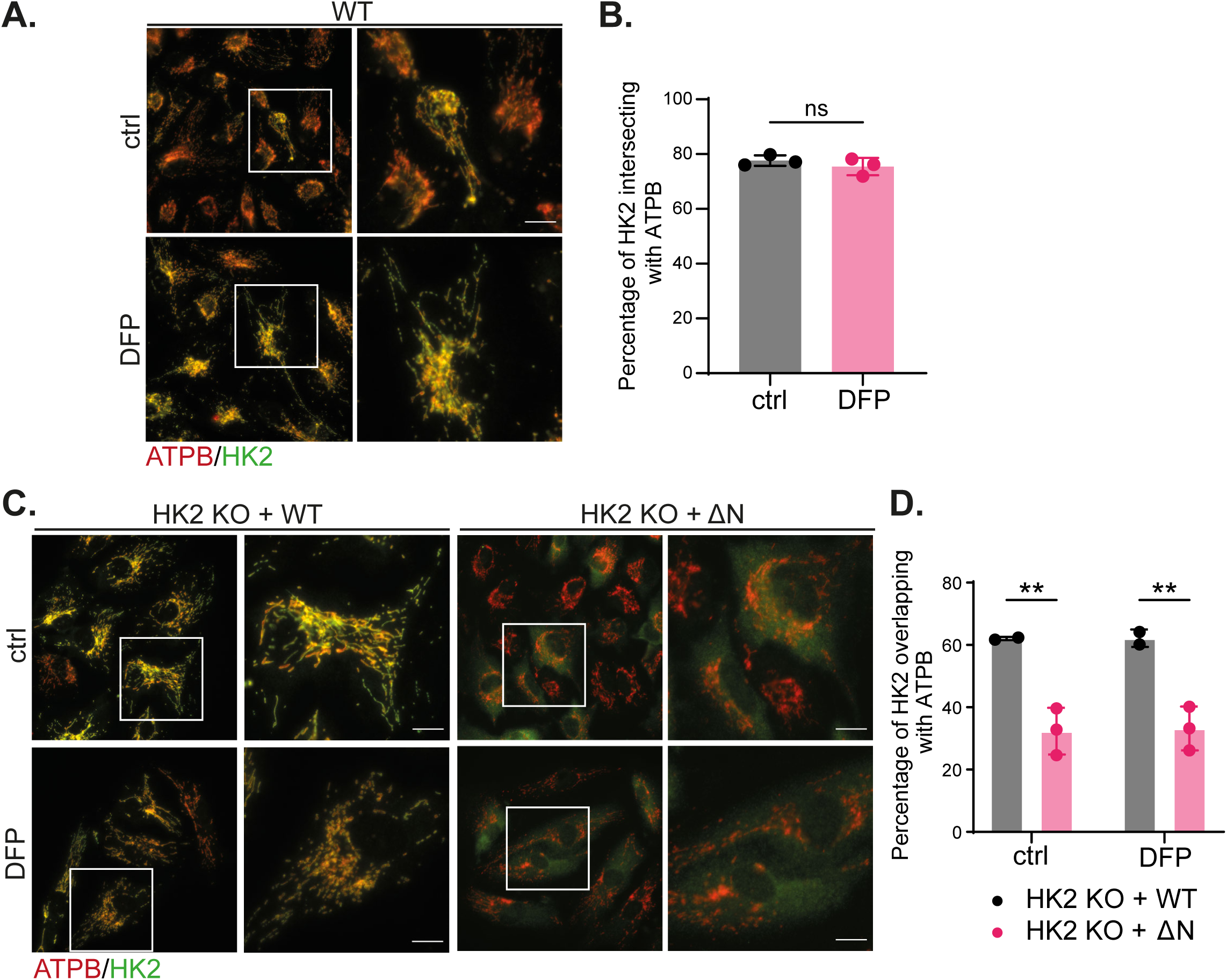
Hexokinase II localisation. **A**. Representative images of ARPE-19 cells stained for ATPB and HK2. Cells were treated for 24 hours ± 1 mM DFP. **B**. Quantification of A: percentage of HK2 signal which overlaps with ATPB. n=3, Student’s t-test. **C**. Representative images of ARPE-19 HK2 KO cells expressing HK2 constructs as indicated, stained and treated as in A. **D**. Quantification of C as in B. n=2-3, two-way ANOVA followed by Sidak’s post-hoc test. **A and C**. Scale bar = 10 µm.

**Figure S3.**
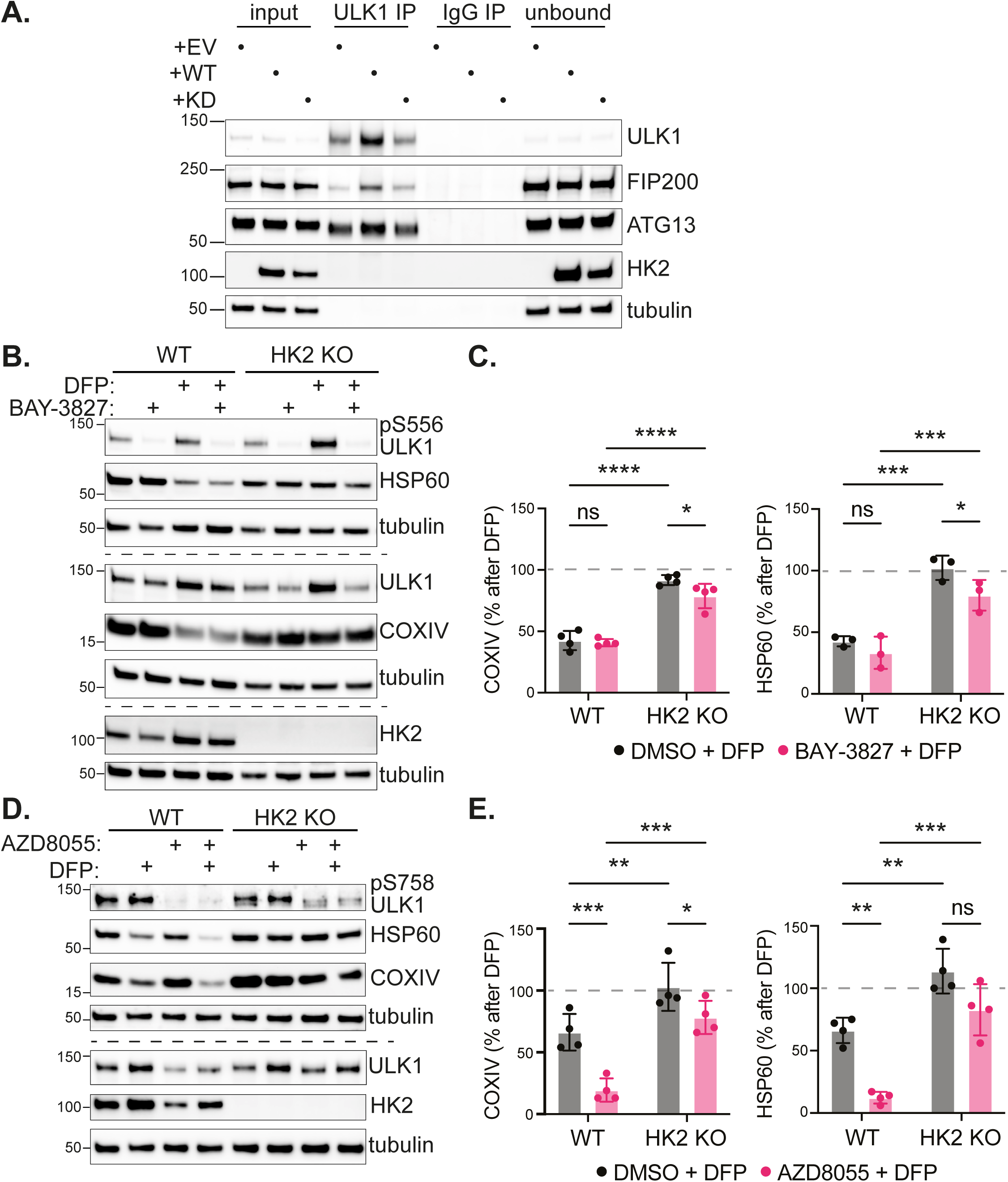
mTOR or AMPK inhibition does not restore mitophagy. **A**. Representative western blot of endogenous ULK1 immunoprecipitation from ARPE-19 HK2 KO cells stably expressing HK2 constructs as indicated. **B**. Representative western blot of ARPE-19 WT or HK2 KO cells treated for 24 hours ± 5 µM BAY-3827 (or 0.1% DMSO control) ± 1 mM DFP. **C**. Quantification of B. Dotted line indicates 100%. n=3-4, two-way ANOVA followed by Fisher’s LSD post-hoc test. **D**. Representative western blot of ARPE-19 WT and HK2 KO cells treated for 24 hours ± 10 µM AZD8055 (or 0.1% DMSO control) ± 1 mM DFP. **E**. Quantification of D. Dotted line indicates 100%. n=4, two-way ANOVA followed by Fisher’s LSD post-hoc test.

**Figure S4.**
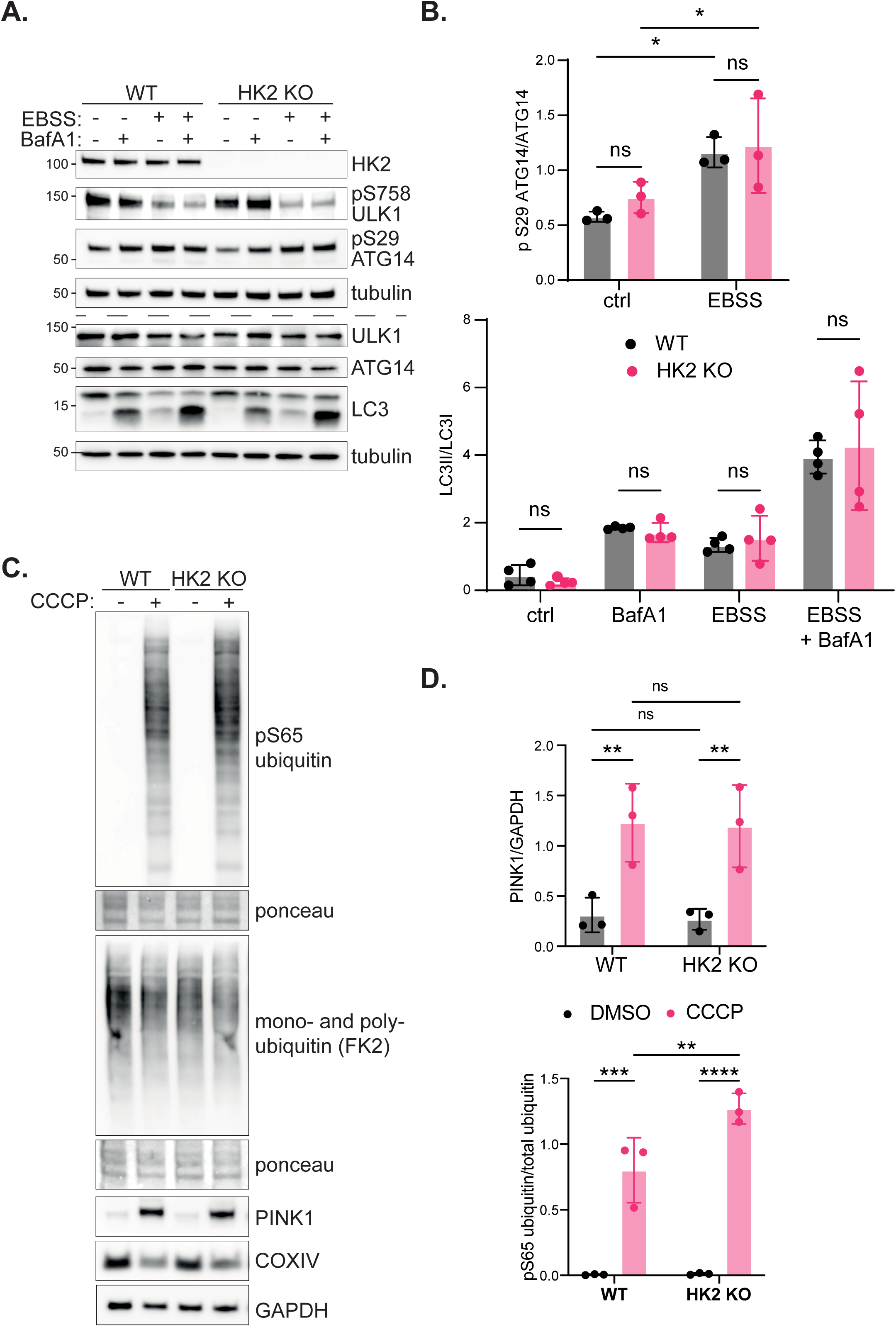
Hexokinase II is not essential for other autophagy pathways. **A**. Representative western blot of ARPE-19 WT or HK2 KO cells cultured in complete media or EBSS for 4 hours ± 50 nM Bafilomycin A1 for the final 2 hours. **B**. Quantification of A. n=3, two-way ANOVA followed by Fisher’s LSD (upper) or Sidak’s (lower) post-hoc test. **C.** Representative western blot of ARPE-19 WT or HK2 KO cells treated for 24 hours ± 20 µM CCCP (or 0.05% DMSO control). **D**. Quantification of E. n=3, two-way ANOVA followed by Fisher’s LSD post-hoc test.

**Figure S5.**
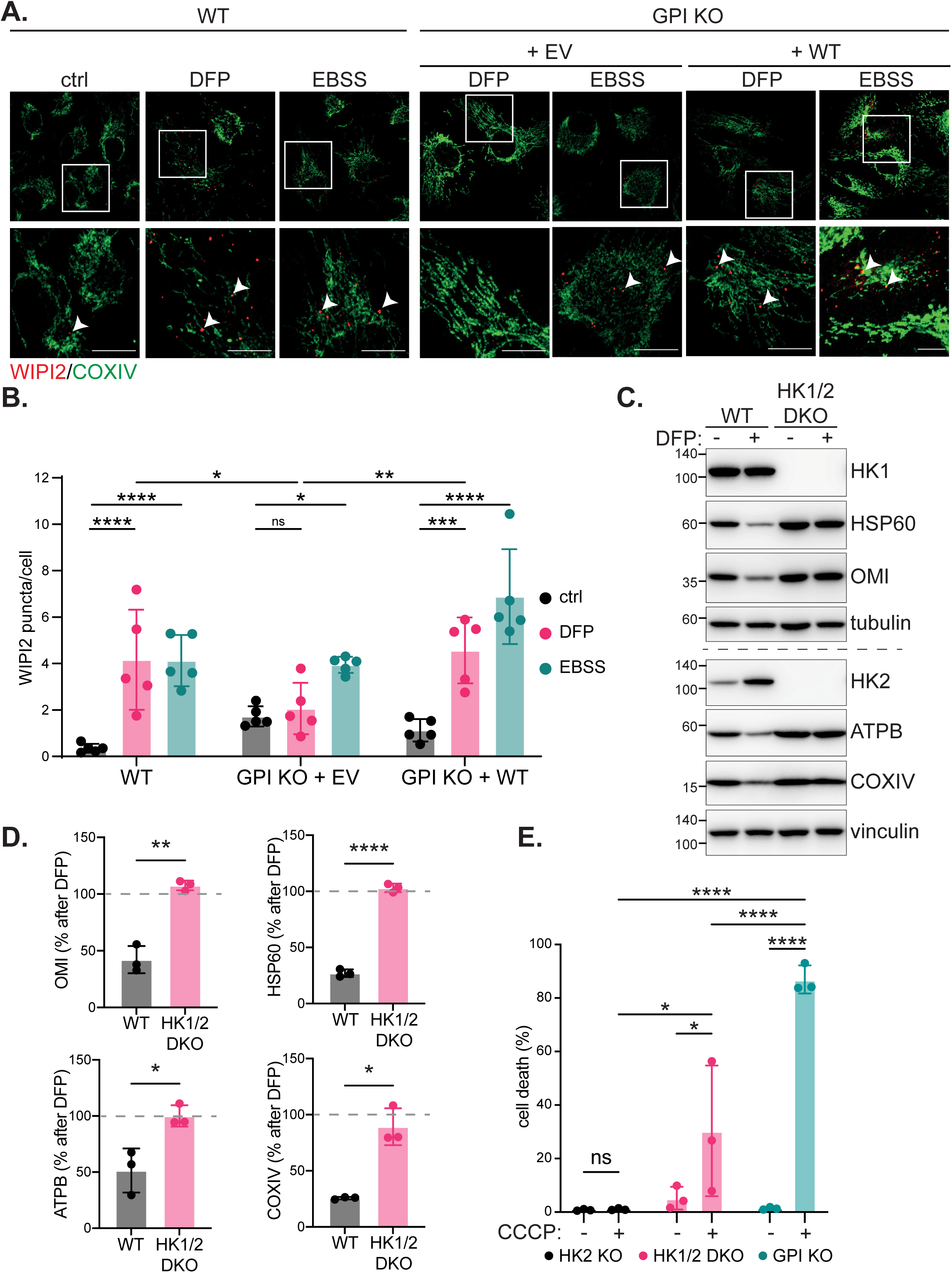
Glycolytic capacity differentially effects distinct mitophagy pathways. **A**. Representative images of ARPE-19 WT or GPI KO cells stably expressing constructs as indicated, stained with WIPI2 and COXIV. Cells were treated for 24 hours ± 1 mM DFP or cultured for 2 hours in EBSS. Arrowheads indicate WIPI2 puncta. Scale bar = 10 µm. **B**. Quantification of A. n=5, two-way ANOVA followed by Tukey’s post-hoc test. **C**. Representative western blot of ARPE-19 WT or HK1/2 DKO cells treated for 24 hours ± 1 mM DFP. **D**. Quantification of C. Dotted line indicates 100%. n=3, Student’s t-test. **E**. ARPE-19 HK2 KO, HK1/2 DKO or GPI KO cells expressing the *mito*-QC reporter were treated with 20 µM CCCP for 24 hours and quantification of cell death was analysed by flow cytometry using DAPI staining as a marker for dead cells. n=3, two-way ANOVA followed by Sidak’s post-hoc test.

